# Altered nitrogen regulation and FNR-dependent metabolism contribute to pressure tolerant growth in adaptive laboratory evolved *Escherichia coli*

**DOI:** 10.64898/2026.12.04.771493

**Authors:** Luke A. Fisher, Saloni R. Dangre, Heidi S. Aronson, John D. Coates, Douglas H. Bartlett

## Abstract

How microorganisms adapt to the high hydrostatic pressures that characterize much of Earth’s biosphere remains poorly understood. To help address this gap, AN62, a previously laboratory-evolved, piezotolerant *Escherichia coli* strain, was used as a genetically tractable model to uncover the molecular basis of growth under elevated hydrostatic pressure. Here, comparative proteomics, metabolomics, and genetic manipulations were used to connect this evolved outcome to its underlying genetic and phenotypic changes. Allelic replacements identified mutations in *glnA*, *ptsP*, and *rho* as essential for growth at 60 MPa, with an additional contribution from *rpoB*. Introducing these four mutant alleles into the ancestral strain, together with restoration of a functional *fnr* allele, reconstructed high pressure growth capacity, enabling growth at 60 MPa–a pressure that prevents ancestral growth–and enhancing growth at 45 MPa. A consequential mutation in *glnA* produced glutamine auxotrophy and a constitutive nitrogen-starvation response, accompanied by increased intracellular glutamate pools. Glutamate and polyamine supplementation enhanced growth at elevated pressure, supporting a broader role for compatible solutes in pressure adaptation. AN62 also exhibited increased expression of anaerobic respiratory and fermentative pathways and elevated hydrogen production compared to its ancestor. The requirement for a functional FNR for 60 MPa growth links anaerobic metabolic capacity to the evolved piezotolerant phenotype. Together, these findings experimentally establish roles for coordinated changes in nitrogen regulation, metabolite accumulation, and anaerobic metabolism with high pressure growth. Striking parallels between the physiological changes associated with high pressure growth in AN62 and responses reported in deep-sea piezophiles are also discussed.

## Introduction

The deep biosphere, comprising deep-sea pelagic and subsurface environments within Earth’s sediments and crust, is defined by high hydrostatic or lithostatic pressure and hosts the majority of Earth’s microbial biomass^1–3^. High pressure exerts strong evolutionary selection on microbes, favoring adaptations that counteract its deleterious effects on membrane lipid curvature and fluidity/phase^4–7^, as well as more pleiotropic perturbations on diverse quaternary structures, and their associated processes such as cell division, replication and translation^8–10^. Microbes that optimally grow above atmosphere pressure (0.1 MPa; megapascals) are termed piezophiles^11^, and despite their presumed ecological importance, mechanisms conferring piezophily remain poorly characterized. Genetic experiments have established a critical role for membrane lipid modification in piezophily^12–15^ along with DNA replication and various other functions^16–20^. In piezo-sensitive microorganisms such as *Escherichia coli*, even moderately elevated pressure significantly impairs fundamental biological processes. At 10 MPa, equivalent to 1,000 meters below sea level, motility is significantly reduced^21^. At higher pressures (20–50 MPa), cell division is inhibited and cells become filamentous^22–24^. DNA synthesis ceases near 50 MPa, followed by the termination of protein synthesis at 60 MPa and transcription at 77 MPa^25^. *E. coli* can survive brief exposure to lethal pressure shocks^26–29^ which is tolerated transiently through induction of stress responses such as upregulating heat shock proteins (GroL/GroS, DnaK/DnaJ), the main heat shock sigma factor RpoH (σ32), and the extra-cytoplasmic stress response sigma factor RpoE (σ24)^30–34^. However, adaptations in mesophiles conferring growth at high pressure are distinct from those facilitating transient survival of lethal pressure shocks and remain comparatively understudied.

Previously, our lab used adaptive laboratory evolution (ALE) to isolate *E. coli* strain AN62, derived from *E. coli* str. K-12 substr. MG1655, after ∼500 generations of growth at elevated hydrostatic pressure. In comparison to its ancestral strain AN62 possesses 17 mutations (Fig. 1, Table 1), a smaller cell size, impaired growth at atmospheric pressure, extended high pressure growth up to 62 MPa, and enhanced synthesis of unsaturated fatty acids (UFAs) with increasing pressure^34–36^. Many of these attributes are shared with deep-sea piezophilic bacteria, suggesting that AN62 could serve as a model system for understanding piezobiology more broadly. Thus far, the only genetic experiment that has been performed with AN62 has demonstrated that its mutation in the acyl-carrier protein gene *acpP* responsible for increased UFA levels with pressure is not required for its piezotolerant growth phenotype^35^. This is remarkable given the well documented importance of membrane unsaturated fatty acids in piezophily^5,9,12^. The aim of this study was to take a more global view of AN62’s properties, both with regard to its proteome, and regarding the identification and characterization of those mutations that are necessary for its improved high pressure growth. The results suggest major synergies between AN62 and deep-sea piezophilic bacteria in energy acquisition and compatible solute synthesis.

**Figure 1:**
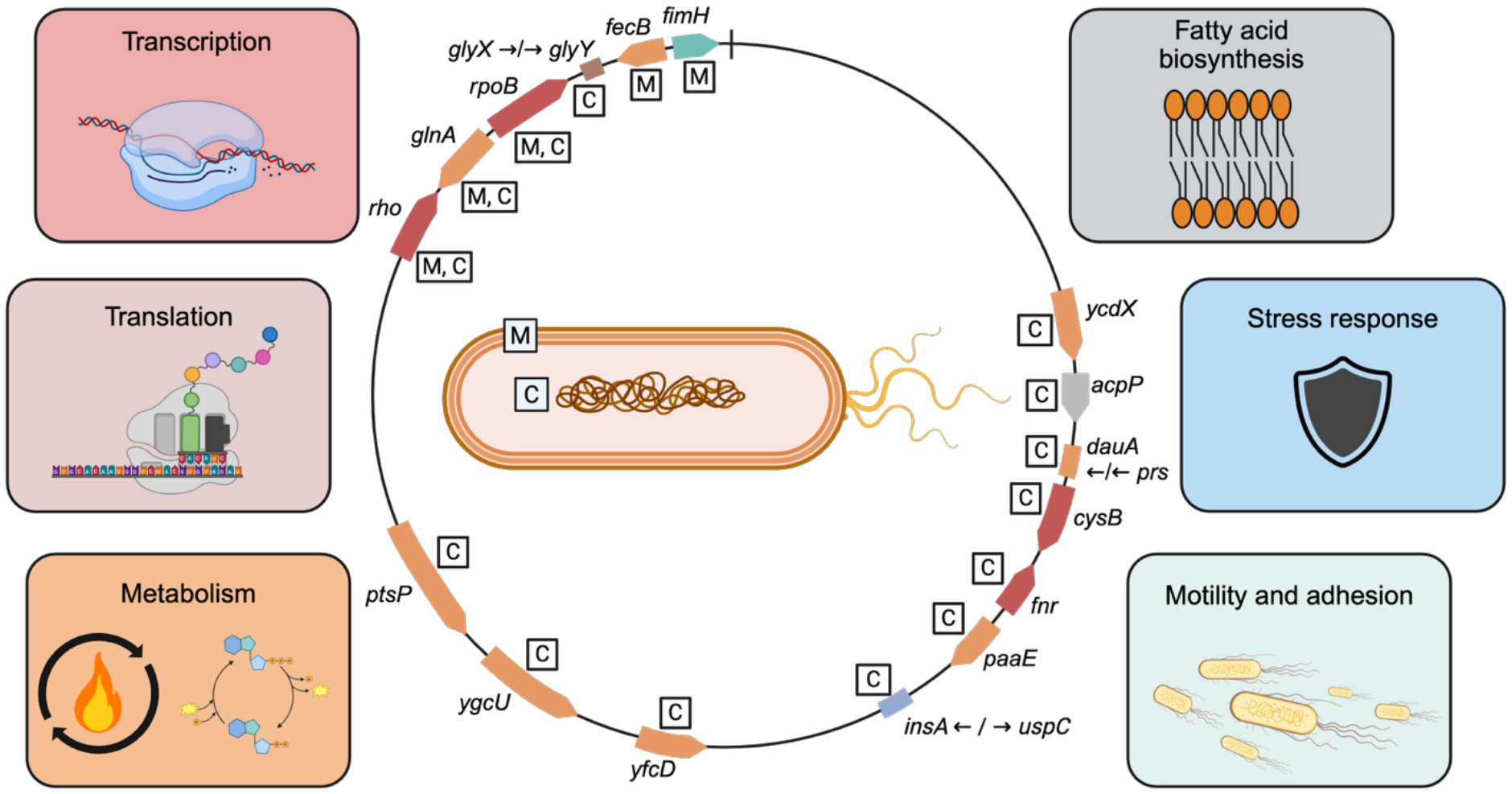
Localization and categorization of unique sequence changes present in the AN62 genome. The black circle represents the AN62 chromosome, and colored arrows and blocks on the line correspond to mutated genes or intergenic regions respectively. The color of the arrow or block corresponds to the primary role of the gene product in different cellular processes shown outside the circle being transcription (red), translation (brown), metabolism (orange), fatty acid biosynthesis (grey), general stress response (blue), and motility and adhesion (teal). An *E. coli* cell in the center shows the location of the protein product for each gene labeled “M” for the membrane, and “C” for the cytosol. For the detailed list of mutations unique to AN62 compared to its parental strain, see Table 1. Figure made using Biorender.

**Table 1:** Complete list of unique mutations in AN62 and *fnr* mutation in the ancestral MG1655 strain based on *breseq* analysis. Note, the *acpP* mutation was previously demonstrated by Allemann et al. (2024) to not be important for high pressure growth in AN62. For the complete list showing shared mutations with the ancestral strain, see Coffin et al. (2024).

| **Evidence** | **Position** | **Mutation** | **Annotation** | **Gene** | **Description** |
|---|---|---|---|---|---|
| **AN62 mutations investigated in this study:** |  |  |  |  |  |
| RA | 1,098,909 | G→T | V11F (GTT→TTT) | *ycdX* | Alkaline phosphatase |
| RA | 1,260,896 | C→A | Intergenic (-93/+32) | *dauA*/*prs* | C4-dicarboxylic acid transporter/phosphoribosylpyrophosphate synthase |
| JC JC | 1,334,738 | IS*1* (–) +9 bp | Coding (884-892/975 nt) | *cysB* | N-acetylserine-responsive cysteine regulon transcriptional activator |
| JC JC | 1,457,145 | IS*4* (–) +11 bp | Coding (716-726/1071 nt) | *paaE* | Ring 1,2-phenylacetyl-CoA epoxidase, NAD(P)H oxidoreductase component |
| JC JC | 1,979,486 | IS*5* (+) +4 bp | Intergenic (-271/-264) | *insA*/*uspC* | IS1 repressor TnpA/universal stress protein |
| RA | 2,419,024 | A→C | I51M (ATT→ATG) | *yfcD* | Putative NUDIX hydrolase |
| RA | 2,898,780 | C→A | L213F (TTG→TTT) | *ygcU* | Putative FAD-containing dehydrogenase |
| RA | 2,966,801 | G→T | A545D (GCT→GAT) | *ptsP* | PTS<sup>Ntr</sup> enzyme: PEP-protein phosphotransferase (enzyme I) |
| RA | 3,966,884 | T→G | D156E (GAT→GAG) | *rho* | Transcription termination factor |
| RA | 4,057,215 | A→G | S274P (TCT→CCT) | *glnA* | Glutamine synthetase |
| RA | 4,182,574 | G→T | D444Y (GAT→TAT) | *rpoB* | RNA polymerase, beta subunit |
| RA | 4,392,557 | +A | Intergenic (+10/-26) | *glyX*/*glyY* | tRNA-Gly/tRNA-Gly |
| RA | 4,392,564 | T→C | Intergenic (+17/-19) | *glyX*/*glyY* | tRNA-Gly/tRNA-Gly |
| RA | 4,392,567 | G→A | Intergenic (+20/-16) | *glyX*/*glyY* | tRNA-Gly/tRNA-Gly |
| RA | 4,513,933 | G→A | L126F (CTT→TTT) | *fecB* | Iron di-citrate transporter subunit |
| MC JC | 4,548,893 | Δ36 bp | Coding (86-121/903 nt) | *fimH* | Minor component of type 1 fimbriae |
| RA | 1,151,745 | T→G | V43G (GTA→GGA) | *acpP* | Acyl carrier protein (ACP) |
| **Ancestral MG1655 mutation investigated in this study:** |  |  |  |  |  |
| JC | 1399468 | (18 bp)<sub>1→2</sub> | Coding (59/753 nt) | *fnr* | DNA-binding transcriptional dual regulator FNR |

## Materials and Methods

### Culturing conditions

*E. coli* strains were grown shaking at 37°C in sterile Luria-Broth (LB) consisting of 10 g Gibco Bacto Tryptone, 10 g sodium chloride, and 5 g Gibco Yeast extract per liter. For solid plates, 17 g L^-1^ Difco agar was added. When appropriate, the medium was amended to 100 µg/mL ampicillin, 50 µg/mL kanamycin, or 15 µg/mL chloramphenicol using filter sterilized stock solutions after autoclaving. To assess growth rate, fresh overnight cultures from colonies were diluted 1:100 into LB and grown in triplicate in 48-well plates and incubated in a SpectraMax iD3 plate reader (Molecular Devices, San Jose, CA, USA) with shaking at 37°C. Optical density was measured at 600 nm (OD600) every 15 minutes. Growth rates were calculated using the exponential growth equation model in Prism 10 version 10.4.1 (GraphPad Software, Boston, MA, USA). For all other growth assessments, OD600 was measured using a Spectronic 20+ spectrophotometer (ThermoFisher Scientific, Waltham, MA, USA).

For growth of *E. coli* at high pressure, overnight shaking cultures were diluted 1:100 and grown in sterile heat-sealable polyethylene bulbs in stainless steel pressure vessels as described previously^36^. When grown in bulbs the LB was amended with filter-sterilized stocks of HEPES buffer and glucose (hereby referred to as HGLB) to a final concentration of 50 mM and 11 mM respectively^36^. Where indicated, the HGLB was amended with sodium nitrate from a filter sterilized stock solution after autoclaving to a final concentration of 10 mM. For growth in minimal medium, strains were grown in M9 minimal salts broth (Teknova, Hollister, CA, USA), which was amended with filter sterilized stock solutions of glucose, ammonium chloride, and where indicated L-glutamine to a final concentration of 20 mM, 18 mM, and 2 mM, respectively. For high pressure growth comparisons, triplicate bulb cultures were prepared as described above and pressurized to 60 MPa. For each assay, triplicate AN62 and MG1655 cultures served as positive and negative controls, respectively, as AN62 grows at 60 MPa whereas MG1655 does not. After 48 hours of growth, OD600 was measured, and growth ratios were calculated by dividing the OD600 of each mutant strain by that of AN62. In this scheme, values less than one indicate impaired growth relative to AN62.

### Sample preparation for label free proteomics

Shaking overnight cultures from colony isolates grown in HGLB were diluted 1:200 into fresh medium. These cultures were grown to exponential phase (OD600 ∼0.3) allowing at least ten division cycles to ensure steady state growth before diluted 1:100 to bulbs. Bulb cultures were grown in triplicate at 37°C in three pressure conditions: 0.1 MPa in dark bottles filled with deionized water, 45 MPa, and 60 MPa. Only AN62 was grown at 60 MPa as MG1655 cannot grow at this pressure. Cells in exponential phase (OD600 ∼0.3) were harvested via centrifugation at 10,000 rcf (relative centrifugal force) for 3 minutes at 4°C and subsequently washed twice with 10 mL of ice cold 1X PBS buffer. Cell pellets were snap frozen in liquid nitrogen and stored at -80°C prior to delivery to the UC San Diego Biomolecular and Proteomics Mass Spectrometry Facility (BPMSF) for protein extraction and mass spectrometry. For proteomics sample preparation methods and mass spectrometry for the construction of the DIA library, see Fisher et al.^37^.

### Proteomics data analysis

Comparisons were carried out using Peaks Studio 11 version 12.5 and proteins with a ±1 log2 fold change and a significance value (-10log P-value) ≥15 were used as thresholds to assess differentially expressed proteins (DEPs). Proteins were assigned further identifiers using the Uniprot ID mapping tool^38^, the Kyoto Encyclopedia of Genes and Genomes (KEGG)^39^, and EcoCyc^40^. Clusters of Orthologous Genes (COG) identifiers were assigned using IMG^41^. Gene lists were downloaded from Regulon DB to classify proteins by regulator^42^. Functional annotation clustering of DEPs was performed using the online tool DAVID (The Database for Annotation, Visualization, and Integrated Discovery) with default parameters and medium stringency^43^. Clusters with EASE scores ≥1 were examined in further detail (Supplemental File 1). In parallel, DEPs were also analyzed using the STRING database^44^ with default settings (Supplemental File 2).

### Strain construction

The genome of AN62 and its parental strain were previously sequenced, and mutations were identified using breseq^35,36,45^. Strains were constructed using the lambda Red recombineering method^46^ by inserting either kanamycin or chloramphenicol cassettes, amplified via polymerase chain reaction (PCR) from purified pKD4 and pKD3 plasmid DNA^46^, respectively, into non-essential genes within 10 kb of the gene of interest in either the ancestral MG1655 strain or AN62. Antibiotic resistance cassettes were amplified via PCR using New England Biolabs Q5^®^ High-Fidelity 2X Master Mix (NEB, Ipswich, MA, USA). Gene candidates were identified in-silico using Benchling Bioresearch software (Benchling, San Francisco, CA, USA). Successful gene insertions were identified via PCR and agarose gel electrophoresis. Alleles between MG1655 and AN62 were then exchanged via P1 transduction^47^. Antibiotic-resistant colonies were then screened via PCR using gene specific primers. PCR products were cleaned using the New England Biolabs Monarch® PCR and DNA Cleanup kit (NEB, Ipswich, MA, USA) and Sanger sequencing was performed at Retrogen (San Diego, CA, USA) to assess the presence of the desired allele sequence. All primers used in this study were ordered from Integrated DNA Technologies (IDT^™^, San Diego, CA, USA; Supplemental Table 1). For simplicity, strains are hereafter referred to as MG1655 (the ancestral *E. coli* strain) or as AN62 backgrounds carrying specific mutations. Superscripts denote the origin of strain-specific alleles; for example, MG1655 *glnA*^AN62^ indicates the MG1655 parental background with the AN62 mutant *glnA* allele. Three independently P1 transduced clones of each strain were used for growth analyses. Wild-type alleles from MG1655 are denoted as WT. See Table 2 for the full list of plasmids, phage, and strains used in this study.

**Table 2:** List of *E. coli* strains, plasmids, and phage used in this study.

| **Strain:** | **Relevant Characteristics:** | **Source:** |
|---|---|---|
| MG1655 | Wild-type ancestral *E. coli* K-12 strain | Coli Genetics Stock Center (CGSC) |
| MGDB1 | Wild-type ancestral *E. coli* K-12 strain, *fnr* (WT) | This study |
| AN62 | Pressure adapted strain derived from MG1655 | Marietou et al., 2015 |
| HON1 | MG1655, *yihL*::kan, *glnA* (WT) | This study |
| HON2 | MG1655, *ppdA*::kan, *ptsP* (WT) | This study |
| HON3 | MG1655, yjaZ::kan, *rpoB* (WT) | This study |
| HON4 | MG1655, *rffG*::kan, *rho* (WT) | This study |
| HON5 | AN62, *yihL*::kan, *glnA* (WT) | This study |
| HON6 | AN62, *ppdA*::kan, *ptsP* (WT) | This study |
| HON7 | AN62, *yjaZ*::kan, *rpoB* (WT) | This study |
| HON8 | AN62, *rffG*::kan, *rho* (WT) | This study |
| HON9 | MG1655, *yjeN*::kan, *glyX→/→glyY* (WT) | This study |
| HON10 | AN62, *yjeN*::kan, *glyX→/→glyY* (WT) | This study |
| HON11 | MG1655, *araH*::kan, *uspC* (WT) | This study |
| HON12 | AN62, *araH*::kan, *uspC* (WT) | This study |
| HON14 | MG1655, *ycgV*::kan, *prs* (WT) | This study |
| HON15 | MG1655, *yciX*::kan, *cysB* (WT) | This study |
| HON16 | AN62, *rffG*::kan, *rho* (D156E) | This study |
| HON17 | MG1655, *rffG*::kan, *rho* (D156E) | This study |
| HON18 | AN62, *ppdA*::kan, *ptsP* (A545D) | This study |
| HON19 | AN62, *yihL*::kan, *glnA* (S274P) | This study |
| HON20 | AN62, *yciX*::kan, *cysB* (WT) | This study |
| HON21 | AN62, *ycgV*::kan, *prs* (WT) | This study |
| HON22 | MG1655, *yihL*::kan, *glnA* (S274P) | This study |
| HON23 | MG1655, *ppdA*::cat, *ptsP* (WT) | This study |
| HON24 | AN62, *yjaZ*::kan, *rpoB* (D444Y) | This study |
| HON25 | AN62, *rffG*::cat, *rho* (D156E) | This study |
| HON26 | MG1655, *yjaZ*::kan, *rpoB* (D444Y) | This study |
| HON27 | AN62, *ppdA*::cat, *ptsP* (A545D) | This study |
| HON28 | AN62, *yihL*::cat, *glnA* (S274P) | This study |
| HON29 | MG1655, Δ*yihL*, *glnA* (S274P), *rffG*::kan, *rho* (D156E) | This study |
| HON30 | MG1655, Δ*yihL*, *glnA* (S274P), *ppdA*::kan, *ptsP* (A545D) | This study |
| HON31 | AN62, *yihL*::kan, *glnA* (WT), *ppdA*::cat, *ptsP* (WT) | This study |
| HON32 | MG1655, Δ*yihL*, *glnA* (S274P), *ppdA*::kan, *ptsP* (A545D), *rffG*::cat, *rho* (D156E) | This study |
| HON33 | AN62, *yifN*::kan, *rho* (D156E) | This study |
| HON34 | MG1655, Δ*yihL*, *glnA* (S274P), Δ*ppdA*, *ptsP* (A545D), Δ*rffG*, *rho* (D156E), *yjaZ*::kan, *rpoB* (D444Y) | This study |
| HON35 | AN62, *yifN*::cmr, *rho* (D156E) | This study |
| HON36 | AN62, Δ*yihL*, *glnA* (WT), Δ*ppdA*, *ptsP* (WT), *yjaZ*::kan, *rpoB* WT | This study |
| HON37 | MG1655, *gntP*::cmr, *fimH* (WT) | This study |
| HON38 | MG1655, *yfcC*::cmr, *yfcD* (WT) | This study |
| HON39 | MG1655, *ymdE*::kan, *ycdX* (WT) | This study |
| HON40 | MG1655, *ymdE*::cmr, *ycdX* (WT) | This study |
| HON41 | MG1655, Δ*yihL*, *glnA* (S274P), Δ*ppdA*, *ptsP* (A545D), *yifN*::cmr, *rho* (D156E), *yjaZ*::kan, *rpoB* (D444Y) | This study |
| HON42 | AN62, Δ*yihL*, *glnA* (WT), Δ*ppdA*, *ptsP* (WT), *yciX*::kan, *cysB* WT | This study |
| HON43 | AN62, *gntP*::cmr, *fimH* (WT) | This study |
| HON44 | AN62, *yfcC*::cmr, *yfcD* (WT) | This study |
| HON45 | MG1655, *ycfH*::kan, *acpP* (WT) | This study |
| HON46 | AN62, *ynaJ*::kan, *fnr* (WT) | This study |
| HON47 | AN62, *ymdE*::kan, *ycdX* (WT) | This study |
| HON48 | MG1655, *ynaJ*::kan, *fnr* (18 bp)<sub>1→2</sub> (*fnr* <sup>–</sup>) | This study |
| HON49 | MG1655; Δ*yihL*, *glnA* (S274P); Δ*ppdA*, *ptsP* (A545D); Δ*yifN*, *rho* (D156E); Δ*yjaZ*, *rpoB* (D444Y); *ynaJ*::kan, *fnr* (WT) | This study |
| HON50 | AN62, *ynaJ*::kan, *fnr* (18 bp)<sub>1→2</sub> (*fnr* <sup>–</sup>) | This study |
| HON52 | MG1655, *yqcE*::kan, *ygcU* (WT) | This study |
| HON53 | AN62, *yqcE*::kan, *ygcU* (WT) | This study |
| HON56 | MG1655, *yjhU*::kan, *fecB* (WT) | This study |
| HON57 | MG1655, *tynA*::kan, *paaE* (WT) | This study |
| HON58 | AN62, *yjhU*::kan, *fecB* (WT) | This study |
| HON59 | AN62, *tynA*::kan, *paaE* (WT) | This study |
| HON60 | MG1655, *fnr*::kan | This study |
| HON61 | AN62, *fnr*::kan | This study |
| HON62 | MG1655; Δ*yihL*, *glnA* (S274P); Δ*ppdA*, *ptsP* (A545D); Δ*yifN*, *rho* (D156E); Δ*yjaZ*, *rpoB* (D444Y); *ynaJ*::kan, *fnr* (WT); *fhuE*::kan, *acpP* (V43G) | This study |
| HON67 | MG1655; Δ*yihL*, *glnA* (S274P); Δ*ppdA*, *ptsP* (A545D); Δ*yifN*, *rho* (D156E); Δ*yjaZ*, *rpoB* (D444Y); Δ*ynaJ*, *fnr* (WT); *cysB*::kan | This study |
| HON69 | MG1655; Δ*yihL*, *glnA* (S274P); Δ*ppdA*, *ptsP* (A545D); Δ*yifN*, *rho* (D156E); Δ*yjaZ*, *rpoB* (D444Y); Δ*ynaJ*, *fnr* (WT); Δ*cysB*; *fhuE*::kan, *acpP* (V43G) | This study |
| **Plasmids and phage:** |  |  |
| pKD46 | Temperature sensitive arabinose inducible helper plasmid encoding λ red genes (γ, β, and exo) | Datsenko & Wanner 2000 |
| pKD3 | Source of chloramphenicol cassette | Datsenko & Wanner 2000 |
| pKD4 | Source of kanamycin cassette | Datsenko & Wanner 2000 |
| pCP20 | Temperature sensitive helper plasmid with thermal induction of FLP synthesis, Amp<sup>R</sup> | Cherepanov et al., 1995 |
| P1*vir* | Transducing phage | Lennox, 1955 |

### Organic acid and H_2_ measurements

Overnight triplicate cultures were grown in HGLB in Hungate tubes at atmospheric pressure at 37°C. Supernatant was collected from 2 mL culture aliquots by centrifugation at 9,000 rcf for 2 min, filtered through 0.22 µm filters, and stored at 4°C until analysis. Formate, acetate, and lactate were quantified by high-performance liquid chromatography on a Shimadzu LC-20AD equipped with a hydrogen-form Aminex HPX-87H column (300 mm x 7.8 mm; BioRad) using a 5 mM sulfuric acid mobile phase at a flow rate of 0.6 mL/min with the column held at 50°C. Organic acids were detected with a Shimadzu SPD-M20A photodiode array detector at 216 nm. Calibration curves were prepared in uninoculated HGLB. Samples for headspace hydrogen measurements were collected from the same Hungate tube cultures using a needle and syringe and stored in 6 mL evacuated Exetainers (Labco, UK). H_2_ was measured by direct injection on a Clarus 590 Gas Chromatograph (GC) (Perkin-Elmer) fitted with a HayeSep N column (60/80 mesh,6 ft x 1/8 in.; Perkin-Elmer), with the oven held at 60°C and argon as the carrier gas at 27 mL/min. For each measurement, 400 µL of headspace was withdrawn from the Exetainer with a gastight syringe and injected directly. H_2_ was detected with a thermal conductivity detector (TCD). A calibration curve spanning 1-25% H_2_ (v/v) was prepared in Exetainers prior to sample measurement.

### Quantification of intracellular glutamate

Colony isolates of MG1655 and AN62 were inoculated into 10 mL of triplicate HGLB cultures and grown overnight at 37°C. Overnight cultures were diluted 1:100 into 15 mL large format bulb-cultures. Bulb cultures were incubated at 37°C at 0.1, 20, 40, or 60 MPa (only for AN62) until reaching mid-exponential growth phase (OD600 ∼0.3-0.4). Following incubation, pressure vessels were opened and bulb cultures were immediately transferred to an ice slurry with occasional agitation for 15-minutes. All subsequent sample-processing steps were performed on ice unless otherwise indicated. The entire 15 mL culture from each bulb was transferred to a prechilled 15 mL conical tube and divided for downstream analyses. For flow cytometry, 1 mL of culture was fixed with formalin for 15 minutes at room temperature and subsequently stored at –80°C. Three milliliters were transferred to glass culture tubes for OD600 measurement using a Spectronic 20+ spectrophotometer. For glutamate analysis, 10 mL of chilled culture was centrifuged at 6,000 × *g* for 5-min at 4°C. The supernatant was discarded, and the cell pellet was resuspended in 10 mL of ice-cold sterile 1% NaCl. The wash step was repeated, and the cell pellet was finally resuspended in 200 µL of sterile water. Washed cells were then inactivated by heating at 100°C for 15 minutes in a thermocycler. Samples were then placed on ice for 10 minutes, and the sample was centrifuged at maximum speed for 5-min at 4°C. The supernatant was filter sterilized and stored at -20°C for later glutamate quantification. Glutamate was quantified from supernatant using the abcam colorimetric glutamate quantification kit (product no. ab83389) by measuring absorbance at 450 nm in a SpectraMax iD3 plate reader against a standard curve. Cellular glutamate concentration was normalized by flow cytometry by staining thawed cells with 1X SYBR green in the dark for 15 minutes followed by a 100-fold dilution ran on a guava flow cytometer. Cytograms and cell counts were analyzed and quantified FlowJo.

## Results

### The proteomic profiles of AN62 and MG1655 are distinct

Label-free proteomics revealed distinct responses to elevated hydrostatic pressure in AN62 and its ancestor, MG1655. At 45 MPa compared to 0.1 MPa (atmospheric pressure), 276 proteins were upregulated and 294 were downregulated in MG1655, whereas 164 and 189 proteins were upregulated and downregulated, respectively, in AN62. These results indicate that AN62 exhibits a substantially reduced proteomic response to pressure compared to the ancestral MG1655 strain (Supplementary File 1). The proteomic profiles of AN62 and MG1655 differed markedly when compared at the same pressure, with 570 and 525 DEPs (Differentially Expressed Proteins) identified at 0.1 MPa and 45 MPa, respectively.

Based on COG (Clusters of Orthologous Genes) function, carbohydrate transport and metabolism (G), coenzyme transport and metabolism (H), and transcription (K) were the most downregulated in MG1655 at 45 MPa, whereas energy production and conversion (C), function unknown (S), and defense mechanisms (V) were among the most upregulated (Supplementary Figs. 1-3). In AN62, amino acid transport and metabolism (E), translation and ribosomal structure and biogenesis (J), and transcription (K) were the most downregulated at high pressure, while energy production and conversion (C), nucleotide transport and metabolism (F), and inorganic ion transport and metabolism (P) were upregulated. At 45 MPa, AN62 was enriched in proteins involved in amino acid transport and metabolism (E), signal transduction mechanisms (T), and energy production and conversion (C) relative to MG1655 (Supplementary Fig. 1). These trends were consistent across both summed log2 fold change (LFC) values and DEP counts, indicating distinct proteomic responses to pressure in AN62 and MG1655 (Supplementary Figs. 2-3). DEPs were further analyzed using DAVID and STRING (see Methods) to identify enriched biological processes and pathways (Supplementary Files 2-3). At 45 MPa, both strains upregulated proteins involved in central metabolic pathways, including the tricarboxylic acid (TCA) cycle, lipoic acid metabolism, as well as proteins localized to the periplasm. AN62 specifically upregulated proteins associated with iron–sulfur cluster binding, anaerobic respiration, cofactor utilization, and nitrate assimilation (particularly at high pressure) compared to MG1655. In contrast, MG1655 exhibited enrichment of stress-related GO (Gene Ontology) terms, including heat shock proteins, universal stress proteins, and peroxidases, suggesting a general stress response. Collectively, proteomic analysis indicates extensive metabolic remodeling in AN62, with respiratory and amino acid metabolism pathways among the most strongly enriched, motivating further analysis.

### Differential expression of anaerobic and fermentative pathways

Comparative proteomic analysis revealed shifts in respiratory pathways consistent with enhanced anaerobic respiration in AN62. AN62 exhibited a markedly higher abundance of hydrogenases and most formate dehydrogenases at 0.1 and 45 MPa compared to MG1655 (Supplementary Table 2, Fig. 2, Supplementary Fig. 4). At least one protein subunit associated with each of the four hydrogenases in *E. coli* was detected, all of which showed increased abundance in AN62 with the exception on hydrogenase I. Formate dehydrogenase H (FdhF), the cytoplasmic component of the formate hydrogenlyase (FHL) complex, which also includes the membrane-associated hydrogenase 3 (HycBCDEFG), catalyzes the oxidation of formate to CO_2_, with electrons transferred to hydrogenase to produce H_2_. FHL is the primary source of H_2_ during fermentative growth in *E. coli*^48,49^. These complexes and essential accessory proteins were significantly more abundant in AN62 compared to MG1655–especially at high pressure (Supplementary Table 2, Supplementary Fig. 4). We also identified increased levels of all nitrate reductase subunits, with the exception of NarY, in AN62 at high pressure (Supplementary Table 2) compared to MG1655. *E. coli* possesses three different nitrate reductases; the quinol-nitrate oxidoreductase A (NRA), consisting of NarGHI subunits, nitrate reductase Z (NRZ) comprised of NarVYZ subunits^50^, and the periplasmic nitrate reductase (Nap) made up of NapAB subunits^51^. AN62 also had higher abundance of DmsA/D, YnfEFG selenate reductase components, molybdenum and nickel cofactor-associated proteins (Supplementary Table 2), and decreased levels of aerobic glycerol 3-phosphate dehydrogenase (GlpD) at high pressure suggesting an anaerobic respiration mode^52–60^. Consistent with these proteomics results, a previously unidentified 18 bp duplication in the coding region of the *fnr* gene was found in the ancestral MG1655 strain (*fnr*^MG^; Table 1), implicating FNR-dependent regulation in this phenotype.

**Figure 2:**
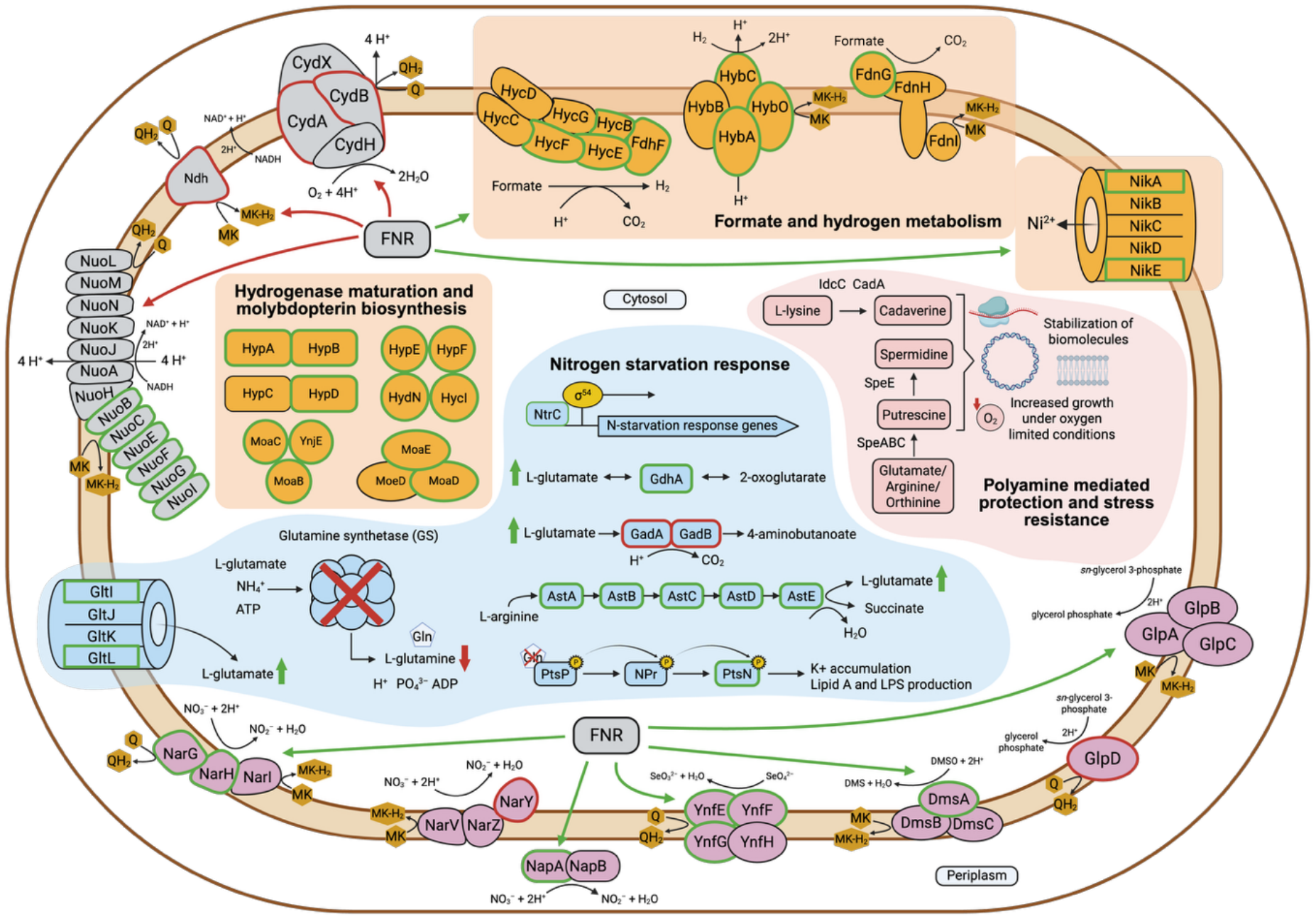
Depiction of an AN62 cell with select differentially expressed proteins based on proteomics data. Proteins with a green outline indicate upregulation (log_2_ fold change ≥1) and proteins with a red outline indicate downregulation (log_2_ fold change ≤1) when comparing AN62 to MG1655 at either the 45 MPa or 0.1 MPa condition. Black outlines indicate the protein was either not detected or not differentially expressed. Shown are cytochrome oxidases (grey), dissimilatory reductases (purple), and proteins involved in the nitrogen starvation response (light blue). Orange proteins are involved in molybdopterin biosynthesis, nickel ion transport, hydrogenase maturation, hydrogen production, and formate metabolism. Outlined in pink is the simplified pathway of polyamine biosynthesis in *E. coli* based on EcoCyc. FNR is depicted as a gray regulatory node, with arrows indicating repression (red) or activation (green) of select FNR controlled genes. The red ‘X’ over the enzyme glutamine synthetase (GS) indicates loss of function resulting in decreased intracellular glutamine concentrations (red arrow) signaling a nitrogen starvation response and expression of genes under RpoN (σ^54^) control. Differential abundance values and protein subunit and enzyme names can be found in Supplementary Table 2 and Supplementary File 3. Figure made using Biorender.

### *fnr* is critical for growth at high pressure

FNR is a key transcriptional regulator orchestrating the expression of hundreds of genes during the shift from aerobic to anaerobic growth^56^. FNR-regulated gene products were consistently more abundant in AN62 than MG1655 (Supplementary Fig. 5). To investigate the role of *fnr* in high pressure growth, *fnr* knockout strains were constructed, the wild-type *fnr* allele was restored in the ancestral MG1655 strain, and the *fnr*^MG^ allele was integrated into the AN62 genome. MG1655 and AN62 *fnr*::kan mutants exhibited similarly impaired high pressure growth ability as the *fnr*^MG^ allele, indicating that this mutation likely results in a loss of function (Supplementary Fig. 6). Restoration of *fnr*^WT^ in MG1655 improved high pressure growth, whereas introduction of the *fnr*^MG^ allele in AN62 reduced high pressure growth (Supplementary Fig. 6). The mutant *fnr* allele also impaired growth at 0.1 MPa, but these effects were exacerbated at pressure, as little to no growth was observed in strain HON50 (AN62 *fnr*^MG^) at 60 MPa (Fig. 3). When grown near their upper pressure limits, nitrate supplementation significantly improved growth in AN62 (*P*≤ 0.0001) and slightly enhanced growth in HON50 and MG1655 (*P*≤ 0.01; Supplementary Fig. 7), providing additional evidence that FNR-dependent anaerobic respiration enhances growth under high pressure. However, restoring the wild-type *fnr* gene alone in MG1655 did not result in growth at 60 MPa (data not shown).

**Figure 3:**
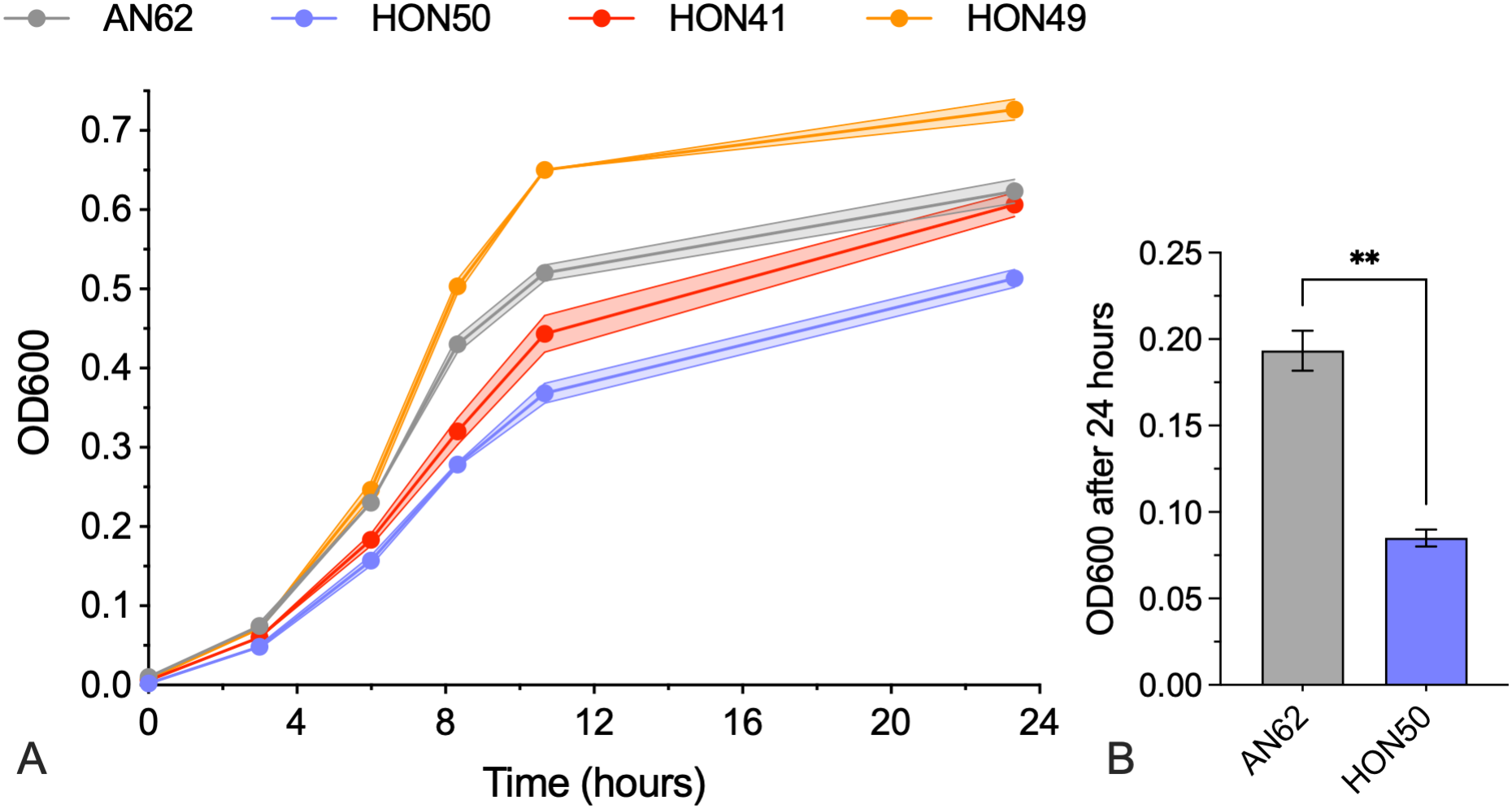
Growth phenotypes associated with *fnr* mutants grown in bulb cultures at 0.1 MPa and at 60 MPa. (A) Growth curves of HON49 (MG1655 *glnA*^AN62^ *ptsP*^AN62^ *rho*^AN62^ *rpoB*^AN62^ *fnr*^WT^), HON41 (MG1655 *glnA*^AN62^ *ptsP*^AN62^ *rho*^AN62^ *rpoB*^AN62^ *fnr*^MG^), AN62, and HON50 (AN62 *fnr*^MG^) incubated at 0.1 MPa. Points represent the average OD600 (y-axis) of three biological replicates from three independent experiments and shaded areas show the standard deviation. (B) OD600 (y-axis) of AN62 and HON50 after 24-hours of growth at 60 MPa. Bars display the average of nine biological replicates and error bars show the standard deviation. OD600 values were compared using a two-tailed unpaired *t*-test with Welch’s correction (**, *P* ≤0.01). All cultures were incubated at 37°C.

At 0.1 MPa, we observed that AN62 bulb cultures uniquely produced bubbles, causing the bulbs to float (Supplementary Fig. 8). This observation, together with the proteomic enrichment of anaerobic respiratory and fermentative pathways in AN62, prompted us to investigate whether AN62 also produced elevated levels of hydrogen gas. Headspace and organic acid analyses of microaerobic Hungate tube cultures revealed substantial differences in fermentation profiles among the strains. H_2_ accumulated to 8.3% of the headspace in AN62 cultures, compared with only 0.35% in MG1655, while the MG1655-derived *fnr* restored ancestral strain MGDB1 and the reconstructed strain HON49 accumulated 9.3% and 10.1% H_2_, respectively (Supplementary Fig. 9). These differences were accompanied by altered organic acid profiles. Relative to MG1655, AN62, MGDB1, and HON49 accumulated more acetate and substantially less formate. Together, these results demonstrate a marked redistribution of anaerobic metabolic end products in strains containing functional *fnr*, with substantially increased H_2_ production and decreased formate accumulation, consistent with an important role for FNR in promoting formate hydrogenlyase dependent H_2_ production^49^.

### Mutations in *glnA*, *ptsP*, and *rho* are essential for growth at high pressure in AN62

The AN62 genome contains 18 unique mutations relative to its ancestor, affecting genes involved in transcription, translation, fatty acid biosynthesis, stress response, and motility^34,35^ (Fig. 1; Table 1). Mutations required for growth at 60 MPa in AN62 were assessed by replacing each mutant gene with the corresponding wild-type allele, with the exception of *acpP*, which was previously shown to have no effect on high pressure growth ability^35^. Restoration of wild-type *ycdX*, *dauA/prs*, *cysB*, *paaE*, *insA/uspC*, *yfcD*, *ygcU*, *glyY/glyX*, *fecB*, and *fimH* in AN62 had little to no effect on growth at 60 MPa. However, restoration of wild-type *glnA*, *rho*, or *ptsP* in AN62 abolished growth, and restoration of the wild-type *rpoB* allele resulted in a modest reduction in growth at 60 MPa (Fig. 4). Given the global role of RpoB in transcription, it is plausible that crosstalk occurs between the mutated version of RpoB and other gene products in AN62^61,62^ particularly with the transcription termination factor Rho, which terminates transcription of upwards of 50% of *E. coli* genes^63,64^. PtsP (EI^Ntr^) is the first enzyme in the nitrogen phosphotransferase system (PTS^Ntr^), a paralog of the sugar PTS system, including two additional cytoplasmic proteins, Npr and PtsN^65–67^. Growth assays based on the work of Lee et al.^68^ indicate that the *ptsP*^AN62^ allele remains functional, as *E. coli* MG1655 Δ*ptsP* strains are extremely sensitive to potassium chloride, and AN62 and the MG1655 *ptsP*^AN62^ mutant is not (Supplementary Fig. 10). *glnA* encodes glutamine synthetase (GS), the sole enzyme responsible for the ATP-dependent conversion of glutamate and ammonium into glutamine–a process critical for nitrogen assimilation and normal growth^69,70^. Together, our results indicate that mutations in *glnA*, *ptsP*, and *rho* are key determinants of high pressure growth in AN62, with *glnA* and *ptsP* implicating altered nitrogen metabolism.

**Figure 4:**
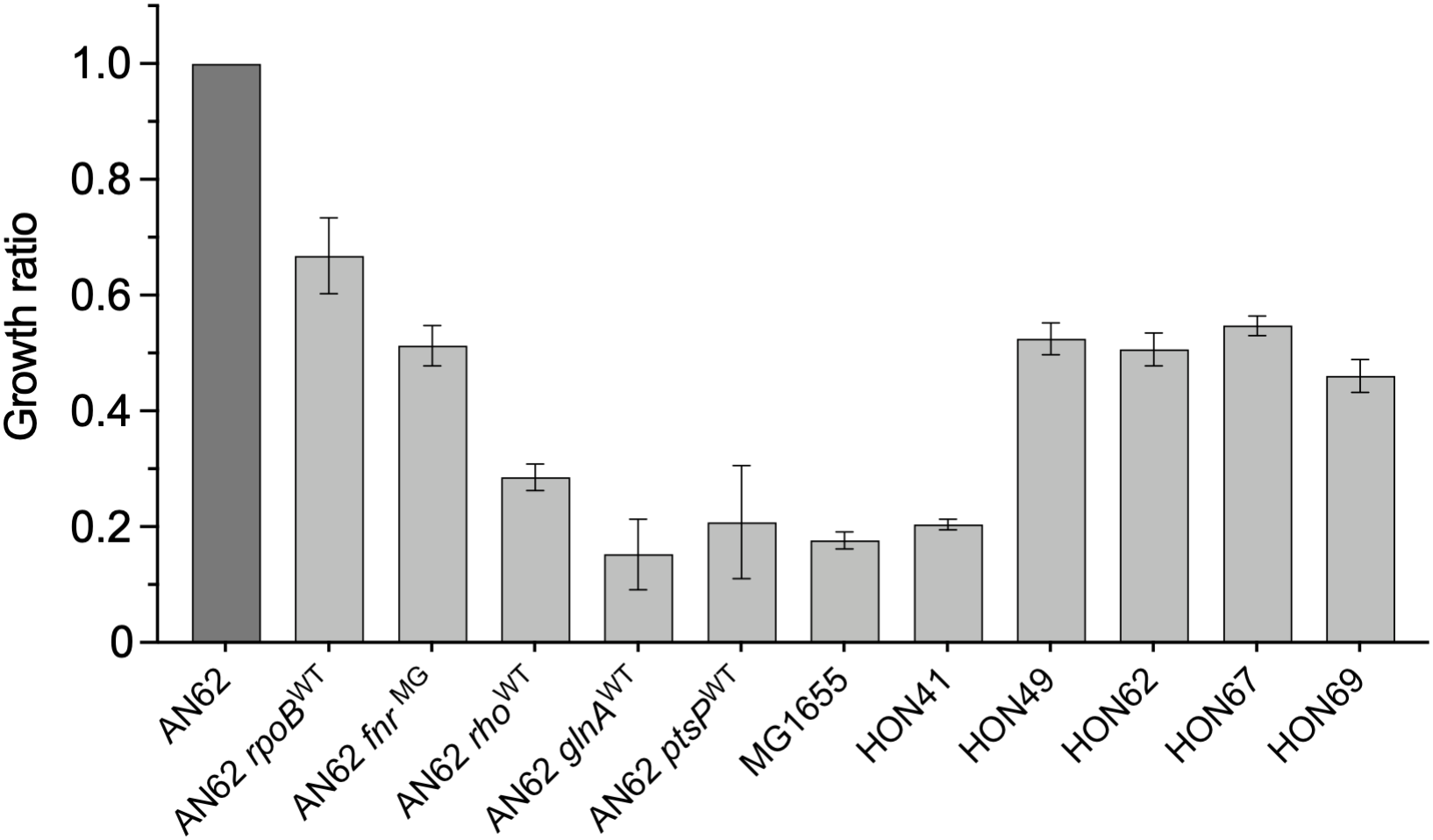
Growth ratios of mutant strains compared to AN62 (dark grey) after 48 hours of growth at 60 MPa, 37°C. Bars show average ratios of biological triplicates from two to three independently P1 transduced clones and error bars show standard deviation. Relevant genotypes are listed below and can be found in Table 3. All strains were grown in bulb cultures in HGLB (see the Methods section for details). HON41: MG1655 *glnA*^AN62^ *ptsP*^AN62^ *rho*^AN62^ *rpoB*^AN62^ *fnr*^MG^ HON49: MG1655 *glnA*^AN62^ *ptsP*^AN62^ *rho*^AN62^ *rpoB*^AN62^ *fnr*^WT^ HON62: MG1655 *glnA*^AN62^ *ptsP*^AN62^ *rho*^AN62^ *rpoB*^AN62^ *fnr*^WT^ *acpP*^AN62^ HON67: MG1655 *glnA*^AN62^ *ptsP*^AN62^ *rho*^AN62^ *rpoB*^AN62^ *fnr*^WT^ *cysB*::kan HON69: MG1655 *glnA*^AN62^ *ptsP*^AN62^ *rho*^AN62^ *rpoB*^AN62^ *fnr*^WT^ Δ*cysB acpP*^AN62^

### AN62 is constitutively nitrogen starved

In *E. coli* and *Salmonella enterica*, *glnA* mutants exhibit glutamine auxotrophy, severe growth defects, and a small-colony phenotype due to loss of glutamine synthetase (GS) activity, which leads to low intracellular glutamine levels and activation of a nitrogen starvation response^69–72^. We found that the S274P *glnA* mutation resulted in glutamine auxotrophy in both AN62 and MG1655 backgrounds. Consistent with this, restoration of *glnA*^WT^ in AN62 rescued growth in glucose-amended M9 minimal medium (data not shown). The mutant allele was also associated with decreased growth rate and a small-colony phenotype in MG1655, indicative of a constitutive nitrogen starvation response^71^. Supplementation of HON22 (MG1655 *glnA*^AN62^) with glutamine fully reversed the small colony and slow growth rate phenotype to wild-type levels (Supplementary Figs. 11-13). In contrast, glutamine addition or restoration of *glnA*^WT^ only partially improved atmospheric pressure growth rate in AN62 (Supplementary Figs. 12-13), suggesting that additional mutations likely contribute to this phenotype. Proteomics supported genetic results, revealing enrichment of RpoN (σ^54^) regulated gene products in AN62, indicative of a nitrogen starvation response^73–75^. Among these proteins, AN62 had considerably higher levels of the glutamate transporters GltI and GltL, as well as the proteins AstABCDE, which constitute the complete major arginine-degrading pathway which yields two molecules of glutamate for each degraded arginine molecule^76^. Furthermore, AN62 had significantly higher levels of glutamate dehydrogenase and lower abundance of GadA and GadB–enzymes involved in glutamate decarboxylation via the glutamate-dependent acid resistance system–suggesting glutamate accumulation in AN62^77^ (Supplementary Table 2). Targeted quantification of glutamate revealed consistently higher intracellular levels in AN62 relative to MG1655 across all tested pressure conditions (Fig. 5A). In MG1655, glutamate increased slightly at 20 MPa, whereas AN62 levels were highest at 20 MPa, intermediate at 0.1 MPa, and lowest at 40 MPa. Supplementation of cultures with glutamate resulted in increased growth at high pressure in MG1655, but did not further enhance AN62 high pressure growth ability (Fig. 5B).

**Figure 5:**
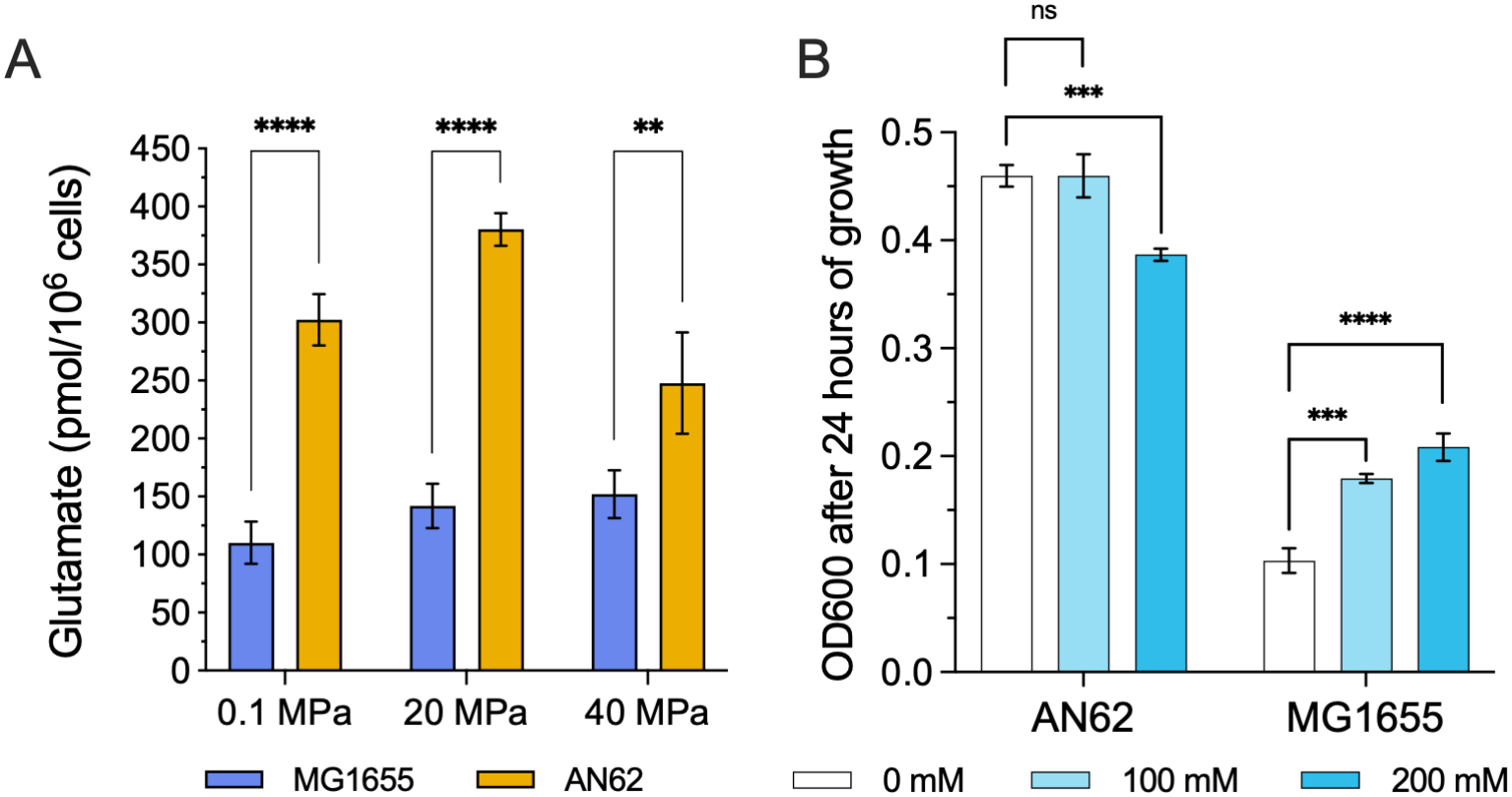
Intracellular glutamate concentrations are elevated in AN62 compared to MG1655 across all tested pressure conditions. (A) Glutamate levels were quantified, normalized by cell count via flow cytometry, and expressed as pmol per 10^6^ cells. (B) Exogenous glutamate supplementation increased growth of MG1655 at 45 MPa, but inhibited growth in AN62 at 200 mM. Bars represent the mean of three biological replicates and error bars show the standard deviation. OD600 was compared among AN62, AN62 *fnr*::kan, and HON50 using an ordinary one-way ANOVA followed by Dunnett’s multiple-comparisons test, with AN62 as the reference group (ns, *P* >0.05; **, *P* ≤0.01; ***, *P* ≤0.001; ****, *P* ≤0.0001).

### Polyamine supplementation improves high pressure growth

In addition to altered glutamate levels between strains, untargeted metabolomics identified several metabolites that were elevated in AN62 including N-acetyl-DL-serine, putrescine, succinic acid, hydroxylamine, α- and ß-amino acids, sugar alcohols, and cadaverine in AN62 under high pressure conditions (Supplementary File 4). Enrichment of N-acetyl-DL-serine is consistent with disrupted sulfur assimilation in AN62, potentially due to the *cysB* loss of function mutation, as O-acetylserine and its isomer N-acetylserine are central metabolic signals in the CysB-regulated sulfur starvation response of *E. coli*^78,79^. In parallel, enrichment of multiple amino acids reflects altered nitrogen assimilation^70^ likely caused by the *glnA*^AN62^ allele, which our genetic and proteomic analyses demonstrated activates a constitutive nitrogen starvation response (Supplementary Figs. 11–14, Supplementary Table 2).

The increase in polyamines in AN62 observed in the metabolomics data, together with their well-established roles in biomolecular stabilization and stress resistance^80–82^, prompted further examination of their effect on high pressure growth. Supplementation of bulb cultures with spermidine, putrescine, or cadaverine significantly improved growth of both MG1655 and AN62 at 45 MPa based on OD600 (Fig. 6). Notably, 10 mM polyamine supplementation markedly improved MG1655 growth, reaching optical densities comparable to those of AN62 in unsupplemented culture medium. Spermine supplementation improved MG1655 growth at 0.5 mM, slightly enhanced growth in both strains at 2 mM, and strongly inhibited growth at concentrations ≥ 5 mM (Fig. 6). To determine whether polyamine associated growth improvement was specific to high pressure stress or instead reflected bulb culture conditions and oxygen availability, cells were grown aerobically with shaking and in bulb cultures at 0.1 and 20 MPa. Supplementation with 5 mM putrescine, cadaverine, or spermidine slightly decreased growth in both strains under aerobic shaking conditions, but improved growth in 0.1 MPa bulb cultures, with notable improvement in MG1655 (Supplementary Fig. 15). At 20 MPa, growth was significantly improved with addition of spermidine, cadaverine, or putrescine in MG1655 compared to unamended growth medium while 20 MPa growth was only slightly improved in AN62 (Supplementary Fig. 15).

**Figure 6:**
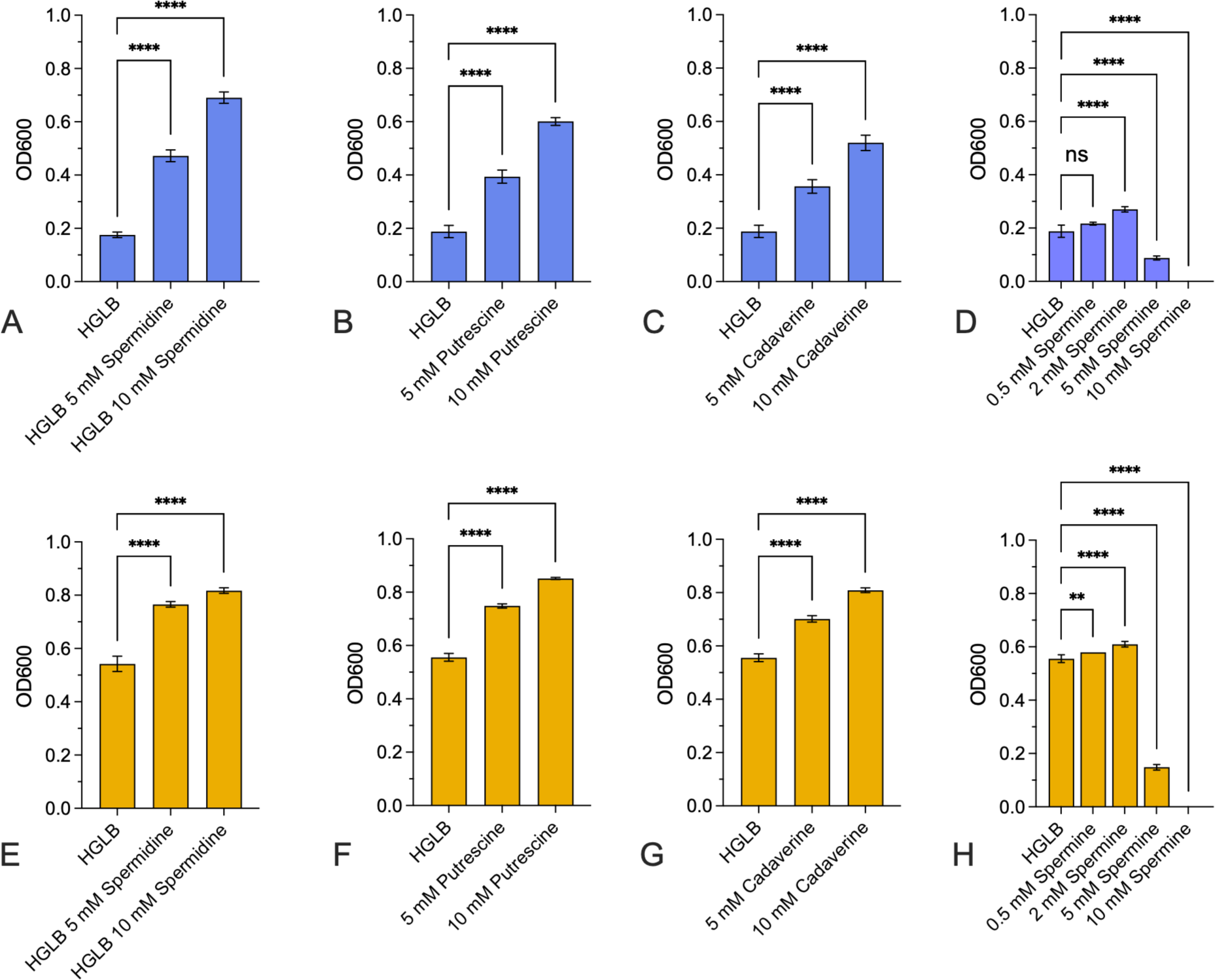
High pressure growth ability is improved with supplementation of most polyamines in MG1655 (purple) and AN62 (yellow). OD600 (y-axis) of MG1655 and AN62 bulb cultures with addition of spermidine (A, E), putrescine (B, F), cadaverine (C, G), and spermine (D, H) after 24-hours of growth at 45 MPa, 37°C. Bars represent the mean of three biological replicates from two independent experiments and error bars show the standard deviation. OD600 values were compared using an ordinary one-way ANOVA followed by Dunnett’s multiple-comparisons test, with the HGLB condition as the reference group (ns, *P* >0.05; **, *P* ≤0.01; ****, *P* ≤0.0001).

Collectively, results from untargeted metabolomics and polyamine supplementation experiments suggest that AN62 accumulates higher levels of polyamines under high pressure conditions and indicate that spermidine, putrescine, or cadaverine enhance growth in bulb cultures, particularly in MG1655. Because this improvement was observed in bulb cultures but not under aerobic shaking conditions, polyamine-associated growth improvement appears to be linked to oxygen availability in addition to the effects of high pressure.

### Engineering a piezotolerant *E. coli* strain

Guided by the proteomic, metabolomic, genomic, and genetic analyses described above, we next sought to determine whether the high pressure growth phenotype of AN62 could be reconstructed in the ancestral MG1655 background. Mutations in *ptsP*, *glnA*, *rpoB*, *rho*, and *fnr* were individually introduced into the ancestral strain, and selected combinations of these alleles were subsequently engineered to test whether they were sufficient to recapitulate growth at 60 MPa. Engineered strains carrying single or combined AN62 alleles failed to grow at 60 MPa (Table 2; data not shown). However, introduction of the wild-type *fnr* gene into HON41 generated HON49 (MG1655 *glnA*^AN62^ *ptsP*^AN62^ *rho*^AN62^ *rpoB*^AN62^ *fnr*^WT^), which enabled enhanced growth at 45 MPa–and was the only engineered strain capable of growth at 60 MPa (Fig. 4, 7). Introduction of AN62 *acpP* and *cysB* mutations, either individually or in combination, into HON49 did not further improve high pressure growth (Table 2; data not shown). Despite reduced growth relative to MG1655 at lower pressures (10–30 MPa), the engineered strains showed progressively increased piezotolerance with the accumulation of AN62 derived mutations, indicating that high pressure growth requires coordinated genetic changes.

**Figure 7:**
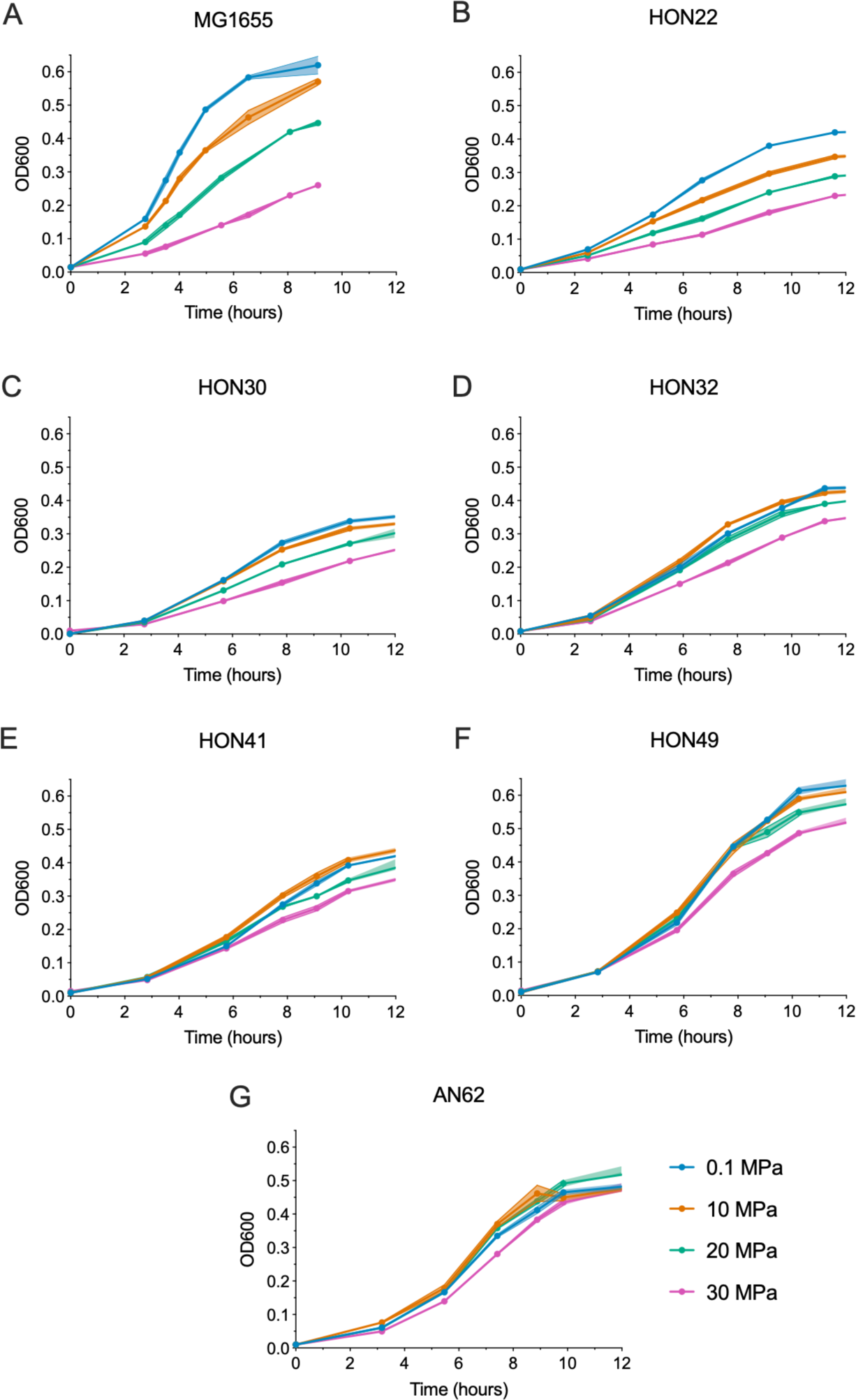
Stepwise replacement of wild-type MG1655 genes with AN62 alleles enhances piezotolerance in the ancestral strain. Growth curves of (A) MG1655, (B) HON22, (C) HON30, (D) HON32, (E) HON41, (F) HON49 and (G) AN62 at 0.1, 10, 20, and 30 MPa. Points represent the average of three biological replicates, and shaded regions indicate the standard deviation. All strains were grown in bulb cultures in HGLB (see the Methods section for details). HON22: MG1655 *glnA*^AN62^ *fnr*^MG^ HON30: MG1655 *glnA*^AN62^ *ptsP*^AN62^ *fnr*^MG^ HON32: MG1655 *glnA*^AN62^ *ptsP*^AN62^ *rho*^AN62^ *fnr*^MG^ HON41: MG1655 *glnA*^AN62^ *ptsP*^AN62^ *rho*^AN62^ *rpoB*^AN62^ *fnr*^MG^ HON49: MG1655 *glnA*^AN62^ *ptsP*^AN62^ *rho*^AN62^ *rpoB*^AN62^ *fnr*^WT^

## Discussion

### Altered nitrogen metabolism results in glutamate accumulation and piezotolerance

In this study, genetics, proteomics, and metabolomics were integrated to identify genetic determinants and physiological processes contributing to high pressure growth in the laboratory evolved *E. coli* strain AN62. Our findings suggest that piezotolerance in the evolved strain is a systems-level phenotype involving coordinated genetic changes resulting in elevated intracellular glutamate and polyamine levels, enhanced anaerobic metabolism, activation of a nitrogen-starvation response, and broader transcriptional reprogramming.

The accumulation of glutamate in AN62 is intriguing considering prior studies linking glutamate and broader amino acid metabolism, transport, and compatible-solute responses to adaptation under elevated hydrostatic pressure in piezophiles such as *Moritella* sp. str. PE36, *Photobacterium profundum* SS9, *Sporosarcina psychrophila* DSM 6497, *Desulfovibrio hydrothermalis* AM13, *Desulfovibrio piezophilus* C1TLV30, *Pseudothermotoga elfii*, and *Shewanella oneidensis* MR-1^83–92^. Although high pressure adapted organisms vary widely in their physiology, the accumulation of compatible solutes, referred to as “piezolytes” (pressure solutes^93^), is a recurring feature across high pressure-adapted prokaryotes and animals. Broadly, piezolytes help maintain macromolecular structure and function under elevated hydrostatic pressure, and can include trimethylamine-N-oxide, glycine betaine, and glutamate^94–98^. Consistent with a role in pressure adaptation, the abundance of particular solutes has been reported to correlate positively with habitat depth or pressure^93,99–101^. Furthermore, glutamate has been shown to accumulate in piezophilic *Desulfovibrio* species and to enhance enzyme activity under high pressure^89,90^. The elevated intracellular glutamate pool in the evolved strain AN62, together with the enhanced high pressure growth of the ancestral strain MG1655 following exogenous supplementation indicates that glutamate can also function as a piezolyte in a non-piezophilic bacterium, and in part contributes to AN62’s piezotolerant growth phenotype.

Glutamate accumulation in AN62 is the consequence of a mutation in the glutamine synthetase (GS) *glnA* gene. This defect has broad physiological consequences, including reduced growth rate, glutamine auxotrophy, and a small-colony phenotype, consistent with previous studies^71,72^. Glutamine is a central metabolite in ammonium assimilation, functioning both as a major nitrogen donor for amino acid, nucleotide, and cell-envelope precursor biosynthesis and as an indicator of cellular nitrogen status^70,102^. Low intracellular glutamine levels trigger a nitrogen-starvation response characterized by increased activity of RpoN (σ^54^) dependent promoters^103^. Proteomics and genetics data were clearly consistent with a constitutive nitrogen starvation state in AN62, with strong enrichment of σ^54^-regulated gene products involved in nitrogen scavenging relative to MG1655. Several of these up-regulated proteins would favor glutamate accumulation, including the glutamate transporters GltI/GltL, the arginine-degradation proteins AstABCDE, and glutamate dehydrogenase, while reduced levels of GadA/GadB and impaired GS-mediated conversion of glutamate to glutamine would limit glutamate consumption^76,104^.

The critical role of altered central nitrogen metabolism for the AN62 piezotolerant phenotype, together with parallels from prior studies of pressure-adapted microorganisms, suggests that nitrogen regulation and sensing may represent an important component of piezophily. In the piezophile *Shewanella violacea*, RpoN activity increases with pressure, concomitantly with increased NtrC levels^105,106^. In *E. coli*, NtrC is part of the NtrBC two-component system, which activates RpoN-dependent transcription during nitrogen limitation and regulates genes involved in nitrogen scavenging and amino acid import^103^. Thus, the higher abundance of NtrC in AN62 relative to MG1655 provides an intriguing parallel to pressure-responsive NtrC accumulation in *S. violacea,* in both cases providing a possible link between nitrogen regulation and high pressure growth. In the piezophile *Desulfovibrio hydrothermalis*, *glnA* is downregulated at high pressure^89^, thus likely leading to glutamate accumulation in a manner that is similar to AN62.

The emergence of both *glnA* and *ptsP* mutations in AN62, each of which was necessary for high pressure growth, suggests a functional interaction between altered nitrogen status and PTS^Ntr^ signaling. PtsP, also known as EI^Ntr^, initiates the PTS^Ntr^ phosphorelay by transferring a phosphate through PtsO (NPr) to PtsN (EIIA^Ntr^)^65–67^. PtsP activity is inhibited by glutamine and stimulated by α-ketoglutarate, allowing the pathway to respond to cellular nitrogen status^107^. Thus, the low-glutamine state caused by impaired GS activity would be expected to favor phosphorylation of the PTS^Ntr^ system. However, this effect alone does not explain why the *ptsP*^AN62^ allele is also required for high pressure growth. The absence of KCl sensitivity indicates that PtsP^A545D^ retains activity, arguing against a simple loss-of-function mechanism. Because A545D lies outside the N-terminal GAF sensory domain and within the C-terminal catalytic region of PtsP, the substitution may instead alter its activity or the coupling of glutamine sensing to autophosphorylation. One possibility is that PtsP^A545D^ remains active at the low but nonzero glutamine concentrations present in AN62, shifting the PTS^Ntr^ system toward greater phosphorylation than would occur with wild-type PtsP. With this reasoning, the *glnA* mutation generates the nitrogen-limitation signal, while *ptsP*^AN62^ alters how strongly that signal is transmitted.

Increased PTS^Ntr^ phosphorelay activity could influence both envelope biogenesis and ion homeostasis. Dephosphorylated PtsO interacts with and inhibits LpxD, an enzyme involved in lipid A biosynthesis; thus, increased PtsO phosphorylation could promote lipid A and LPS production^108^. In addition, because dephosphorylated PtsN inhibits TrkA, a component of the Trk K^+^ uptake system, increased PtsN phosphorylation could enhance K^+^ uptake^109^. Because K^+^ uptake and glutamate accumulation are tightly coupled during osmotic adaptation in *E. coli* ^110,111^, any increase in Trk-dependent K^+^ uptake could be matched by the enlarged glutamate pool favored by impaired GS activity in AN62^104^, with glutamate serving as a counter anion to help maintain charge balance while also acting as a piezolyte. Beyond this potential contribution to ion homeostasis, the PtsO-LpxD connection represents a second possible route to high pressure growth through its predicted effect on outer-membrane biogenesis. High pressure has also been shown to permeabilize the outer membrane of *E. coli* and promote lipid A loss, suggesting that maintaining outer-membrane biogenesis may be advantageous under pressure^112,113^. At pressures comparable to those investigated here, a genome-wide deletion screen identified *tolB*, which encodes a component of the Tol–Pal envelope complex, and *rffT*, which is required for enterobacterial common antigen biosynthesis, as necessary for *E. coli* K-12 growth at 40 MPa^114^. Sustained lipid A biosynthesis and appropriate ion homeostasis may therefore help AN62 preserve envelope function under pressure.

### FNR-dependent anaerobic metabolism supports high pressure growth

Another striking AN62 phenotype was the enrichment of proteins associated with anaerobic respiration and fermentation relative to MG1655, consistent with the presence of a wild type *fnr* allele in AN62 and a defective MG1655 *fnr* allele. FNR is a global transcriptional regulator that controls hundreds of genes and coordinates the transition from aerobic to anaerobic growth. This transition is likely important under the culture conditions used, as oxygen is likely depleted in sealed bulb cultures and glucose is available for fermentation. However, the effect of *fnr* was not limited to a general response to oxygen depletion. Deletion of *fnr* impaired high pressure growth in AN62, and introduction of the wild type allele to MG1655 improved growth under pressure. Furthermore, growth at 60 MPa was only achieved upon restoration of *fnr* in strain HON41 MG1655; *glnA* (S274P), *ptsP* (A545D), *rho* (D156E), *rpoB* (D444Y) to generate HON49 MG1655; *glnA* (S274P), *ptsP* (A545D), *rho* (D156E), *rpoB* (D444Y), *fnr* (WT). Collectively, our findings suggest that FNR-dependent anaerobic physiology contributes directly to high pressure growth in AN62, consistent with a broader association between anaerobic growth modes and piezotolerant or piezophilic growth. In microbial trench communities, pressure has been shown to stimulate anaerobic reductases even under oxic conditions^115^. Similarly, studies of naturally occurring piezophiles have reported the upregulation of alternative reductases at high pressure, even in the absence of their respective electron acceptors^85,86,116,117^ while supplementation with these electron acceptors can enhance high pressure growth^118–122^.

AN62 showed increased abundance of formate oxidation and H_2_ production proteins and produced substantially more H_2_ than MG1655 at 0.1 MPa. Genetic reconstruction showed that *fnr*^WT^ was sufficient to restore high H_2_ production and reduce intracellular formate, whereas the nonfunctional *fnr* allele caused formate accumulation and nearly abolished H_2_ production. Thus, restoration of FNR function appears to allow flux through the formate hydrogenlyase pathway, likely by enabling the anaerobic regulatory and hydrogenase maturation programs required for FHL activity^123–125^. While this phenotype is explained by the *fnr* allele, it is notable that formate and H_2_ metabolism have also emerged as pressure responsive features in several piezophilic and hadal microbial systems, where these pathways have been linked to fermentative energy metabolism, pH homeostasis, and redox balance under elevated hydrostatic pressure^88,126–128^. FNR restoration could promote FHL activity by supporting *fhlA* transcription, while FhlA activates FHL genes from σ^54^ dependent promoters. Because the Ntr nitrogen-starvation regulon also uses σ^54^-RNA polymerase, the two responses may intersect in AN62, although direct regulatory coupling remains to be demonstrated^129–131^. The restoration of *fnr*^WT^ during the ALE suggests that FNR-dependent anaerobic metabolism was selectively favored during growth under sealed high pressure conditions, potentially including enhanced formate conversion to H_2_ as one mechanism for maintaining redox balance.

AN62 and MG1655 also differed markedly in proteins associated with electron transport. One of the clearest contrasts was between the two primary NADH dehydrogenases in *E. coli*: NDH-2 was more abundant in MG1655, whereas multiple subunits of the proton-translocating NDH-1 complex were more abundant in AN62 at 45 MPa (Table). This distinction is physiologically relevant because NDH-2 transfers electrons from NADH to quinones without contributing to proton motive force, whereas NDH-1 couples NADH oxidation to proton translocation and can therefore support ATP synthesis through respiratory energy conservation^132–135^. Although respiratory flux was not measured directly, the enrichment of NDH-1 subunits in AN62 suggests that the evolved strain may preserve a more energy conserving electron transport architecture under pressure. This interpretation is consistent with studies of piezophiles which have found that NADH dehydrogenases, terminal oxidases, and ATP synthase subunits can be responsive to pressure^86,89,136,137^. Terminal oxidase abundance also differed between strains: CydA and CydB, subunits of cytochrome bd-I, were lower in AN62 and in some conditions not detected, whereas they were more abundant in MG1655. Because cytochrome bd-I is induced under low oxygen and oxidative stress conditions, including reactive oxygen stress, its higher abundance in MG1655 may reflect a stress-associated respiratory response in the pressure sensitive strain rather than an adaptive feature of high pressure growth^138,139^. Together with the FNR-dependent formate and H_2_ phenotype, these data suggest that AN62 growth at high pressure involves coordinated remodeling of redox metabolism, including increased formate disposal and a shift toward more energy conserving electron transport.

### Accumulation of polyamines support high pressure growth in *E. coli*

Another key finding from this study was that AN62 accumulated higher levels of polyamines, and that supplementation with cadaverine, putrescine, and spermidine improved growth in sealed bulb cultures and under elevated hydrostatic pressure. Polyamines are small, positively charged organic molecules that are broadly conserved across bacteria, archaea, and eukaryotes and are important for normal cellular growth. In *E. coli*, much of the cellular polyamine pool is associated with RNA, where polyamines promote 30S ribosomal subunit assembly and stimulate translation^81^. Polyamines also contribute to bacterial stress tolerance, including protection against oxidative and osmotic stress. These properties suggest that polyamine accumulation in AN62 may help preserve growth-related processes during high pressure cultivation. Furthermore, polyamines stabilize membrane organization in *E. coli*^140^, raising the possibility that their accumulation in AN62 helps maintain highly pressure sensitive membrane structure under elevated hydrostatic pressure.

Although direct experimental evidence is limited, comparative studies of piezophiles point to a broader association between polyamine biosynthesis and high pressure adaptation. Comparative genomic analyses of *Shewanella* species found that polyamine biosynthesis gene families were detected in the abyssal/hadal strains *Shewanella benthica* DB21MT-2 and *S. violacea* DSS12, but were absent in the non-pressure-adapted bathypelagic strains^141^. Similarly, DeLong et al.^142^ found that functional annotations associated with polyamine ABC transporters and polyamine metabolism were more highly represented in deep-water microbial communities, and Wang and Sun reported abundant putrescine and spermidine synthesis and transport pathways in deep-sea hydrothermal sediment metagenomes^143^. More directly, Singh et al.^144^ found that polyamine biosynthetic pathways were upregulated in a deep-sea yeast strain exposed to high pressure. The increased abundance of polyamines in AN62, together with the growth enhancement observed in both strain backgrounds upon polyamine supplementation, suggests that polyamine accumulation may contribute to pressure tolerance in *E. coli*. The enrichment of polyamine biosynthesis, metabolism, and transport functions in pressure-adapted isolates and deep-sea microbial communities further supports a broader role for these compounds in adaptation to elevated hydrostatic pressure.

## Conclusions

By integrating genetic, proteomic, and metabolomic analyses, we identified key determinants of high pressure growth in the previously laboratory-evolved *Escherichia coli* strain AN62. Guided by these findings, we reconstructed significantly improved high pressure growth capacity through targeted genetic modifications in the ancestral background, representing, to our knowledge, the first such reconstruction in *E. coli*. Altered nitrogen metabolism, glutamate accumulation, and FNR-dependent anaerobic metabolism emerged as central features of this adaptation, revealing striking physiological parallels with environmental piezophiles. These parallels suggest that adaptation to high pressure can draw on common physiological strategies across distinct evolutionary histories.

## References

1 Picard, A. & Daniel, I. Pressure as an environmental parameter for microbial life — A review. Biophysical Chemistry 183, 30–41 (2013). 10.1016/j.bpc.2013.06.019

2 Bar-On, Y. M., Phillips, R. & Milo, R. The biomass distribution on Earth. Proceedings of the National Academy of Sciences 115, 6506–6511 (2018). doi:10.1073/pnas.1711842115

3 Merino, N. et al. Living at the Extremes: Extremophiles and the Limits of Life in a Planetary Context. Frontiers in Microbiology 10 (2019). 10.3389/fmicb.2019.00780

4 DeLong, E. F. & Yayanos, A. A. Adaptation of the Membrane Lipids of a Deep-Sea Bacterium to Changes in Hydrostatic Pressure. Science 228, 1101–1103 (1985). doi:10.1126/science.3992247

5 Tamby, A., Sahonero-Canavesi, D. X. & Villanueva, L. Exploring robustness of hybrid membranes under high hydrostatic pressure and temperature. Frontiers in Microbiology Volume 15 - 2024 (2024). 10.3389/fmicb.2024.1470844

6 Tamby, A., Sinninghe Damsté, J. S. & Villanueva, L. Microbial membrane lipid adaptations to high hydrostatic pressure in the marine environment. Frontiers in Molecular Biosciences Volume 9 - 2022 (2023). 10.3389/fmolb.2022.1058381

7 Winnikoff, J. R. et al. Homeocurvature adaptation of phospholipids to pressure in deep-sea invertebrates. Science 384, 1482–1488 (2024). doi:10.1126/science.adm7607

8 Daniel, I., Oger, P. & Winter, R. Origins of life and biochemistry under high-pressure conditions. Chemical Society Reviews 35, 858–875 (2006). 10.1039/b517766a

9 Oger, P. M. & Jebbar, M. The many ways of coping with pressure. Research in microbiology 161, 799–809 (2010).

10 Meersman, F. & McMillan, P. F. High hydrostatic pressure: a probing tool and a necessary parameter in biophysical chemistry. Chemical Communications 50, 766–775 (2014). 10.1039/C3CC45844J

11 Yayanos, A. A. Microbiology to 10,500 meters in the deep sea. Annu Rev Microbiol 49, 777–805 (1995). 10.1146/annurev.mi.49.100195.004021

12 Allen, E. E., Facciotti, D. & Bartlett, D. H. Monounsaturated but Not Polyunsaturated Fatty Acids Are Required for Growth of the Deep-Sea Bacterium*Photobacterium profundum* SS9 at High Pressure and Low Temperature. Applied and Environmental Microbiology 65, 1710–1720 (1999). doi:10.1128/AEM.65.4.1710-1720.1999

13 Usui, K. et al. Eicosapentaenoic acid plays a role in stabilizing dynamic membrane structure in the deep-sea piezophile Shewanella violacea: a study employing high-pressure time-resolved fluorescence anisotropy measurement. Biochim Biophys Acta 1818, 574–583 (2012). 10.1016/j.bbamem.2011.10.010

14 Allen, E. E. & Bartlett, D. H. FabF is required for piezoregulation of cis-vaccenic acid levels and piezophilic growth of the deep-Sea bacterium Photobacterium profundum strain SS9. J Bacteriol 182, 1264–1271 (2000). 10.1128/jb.182.5.1264-1271.2000

15 Kawamoto, J. et al. Favourable effects of eicosapentaenoic acid on the late step of the cell division in a piezophilic bacterium, Shewanella violacea DSS12, at high-hydrostatic pressures. Environ Microbiol 13, 2293–2298 (2011). 10.1111/j.1462-2920.2011.02487.x

16 Bidle, K. A. & Bartlett, D. H. RecD Function Is Required for High-Pressure Growth of a Deep-Sea Bacterium. Journal of Bacteriology 181, 2330–2337 (1999). doi:10.1128/jb.181.8.2330-2337.1999

17 Eloe, E. A., Lauro, F. M., Vogel, R. F. & Bartlett, D. H. The deep-sea bacterium Photobacterium profundum SS9 utilizes separate flagellar systems for swimming and swarming under high-pressure conditions. Applied and environmental microbiology 74, 6298–6305 (2008).

18 Lauro, F. M. et al. Large-scale transposon mutagenesis of Photobacterium profundum SS9 reveals new genetic loci important for growth at low temperature and high pressure. Journal of bacteriology 190, 1699–1709 (2008).

19 El-Hajj, Z. W. et al. Importance of proteins controlling initiation of DNA replication in the growth of the high-pressure-loving bacterium Photobacterium profundum SS9. Journal of bacteriology 191, 6383–6393 (2009). 10.1128/jb.00576-09

20 Myka, K. K., McGlynn, P. & Ferguson, G. P. Insights into the initiation of chromosome II replication of the pressure-loving deep-sea bacterium Photobacterium profundum SS9. Microbiology 164, 920–933 (2018). 10.1099/mic.0.000663

21 Meganathan, R. & Marquis, R. E. Loss of bacterial motility under pressure. Nature 246, 525–527 (1973).

22 Zobell, C. E. & Cobet, A. B. FILAMENT FORMATION BY ESCHERICHIA COLI AT INCREASED HYDROSTATIC PRESSURES. Journal of bacteriology 87, 710–719 (1964).

23 Ishii, A., Sato, T., Wachi, M., Nagai, K. & Kato, C. Effects of high hydrostatic pressure on bacterial cytoskeleton FtsZ polymers in vivo and in vitro. Microbiology 150, 1965–1972 (2004). 10.1099/mic.0.26962-0

24 Cui, X.-H. et al. Corrigendum: N-terminus GTPase domain of the cytoskeleton protein FtsZ plays a critical role in its adaptation to high hydrostatic pressure. Frontiers in Microbiology Volume 16 - 2025 (2025). 10.3389/fmicb.2025.1567029

25 Yayanos, A. A. & Pollard, E. C. A Study of the Effects of Hydrostatic Pressure on Macromolecular Synthesis in Escherichia coli. Biophysical Journal 9, 1464–1482 (1969). 10.1016/S0006-3495(69)86466-0

26 Sharma, A. et al. Microbial activity at gigapascal pressures. Science (New York, N.Y.) 295, 1514–1516 (2002).

27 Griffin, P. L., Adrienne, K., Andrew, S. & and Hemley, R. J. Differential high pressure survival in stationary-phase Escherichia coli MG1655. High Pressure Research 31, 325–333 (2011). 10.1080/08957959.2010.550891

28 Vanlint, D., Rutten, N., Michiels, C. W. & Aertsen, A. Emergence and stability of high-pressure resistance in different food-borne pathogens. Appl Environ Microbiol 78, 3234–3241 (2012). 10.1128/aem.00030-12

29 Vanlint, D., Rutten, N., Govers, S. K., Michiels, C. W. & Aertsen, A. Exposure to high hydrostatic pressure rapidly selects for increased RpoS activity and general stress-resistance in Escherichia coli O157:H7. Int J Food Microbiol 163, 28–33 (2013). 10.1016/j.ijfoodmicro.2013.02.001

30 Welch, T. J., Farewell, A., Neidhardt, F. C. & Bartlett, D. H. Stress response of Escherichia coli to elevated hydrostatic pressure. Journal of Bacteriology 175, 7170–7177 (1993). 10.1128/jb.175.22.7170-7177.1993

31 Aertsen, A. et al. Heat Shock Protein-Mediated Resistance to High Hydrostatic Pressure in Escherichia coli. Applied and Environmental Microbiology 70, 2660–2666 (2004). 10.1128/AEM.70.5.2660-2666.2004

32 Malone, A., Chung, Y.-K. & Yousef, A. Genes of Escherichia coli O157:H7 That Are Involved in High-Pressure Resistance. Applied and Environmental Microbiology 72, 2661–2671 (2006). 10.1128/AEM.72.4.2661-2671.2006

33 Aertsen, A. & Michiels, C. W. The high-pressure shock response in Escherichia coli: a short survey. High Pressure Research 27, 121–124 (2007). 10.1080/08957950601076450

34 Coffin, C. H. et al. Response and adaptation of the transcriptional heat shock response to pressure. Frontiers in Microbiology Volume 15 - 2024 (2024). 10.3389/fmicb.2024.1470617

35 Allemann, M. N. et al. Adaptation to high pressure; insights from the genome of an evolved *Escherichia coli* strain with increased piezotolerance. bioRxiv, 2024.2009.2024.613341 (2024). 10.1101/2024.09.24.613341

36 Marietou, A., Nguyen, A. T. T., Allen, E. E. & Bartlett, D. H. Adaptive laboratory evolution of Escherichia coli K-12 MG1655 for growth at high hydrostatic pressure. Frontiers in microbiology 5, 749–749 (2015). 10.3389/fmicb.2014.00749

37 Fisher, L. A. et al. Adaptive laboratory evolution of E. coli to magnesium chloride stress reveals noncanonical routes to broad chaotropic salt resistance. Frontiers in Microbiology Volume 17 - 2026 (2026). 10.3389/fmicb.2026.1898632

38 Consortium, T. U. UniProt: the Universal Protein Knowledgebase in 2025. Nucleic Acids Research 53, D609–D617 (2024). 10.1093/nar/gkae1010

39 Kanehisa, M., Furumichi, M., Sato, Y., Matsuura, Y. & Ishiguro-Watanabe, M. KEGG: biological systems database as a model of the real world. Nucleic Acids Research 53, D672–D677 (2024). 10.1093/nar/gkae909

40 Keseler, I. M. et al. EcoCyc: a comprehensive database of Escherichia coli biology. Nucleic acids research 39, D583–590 (2011).

41 Chen, I. A. et al. The IMG/M data management and analysis system v.6.0: new tools and advanced capabilities. Nucleic acids research 49, D751–D763 (2021).

42 Salgado, H. et al. RegulonDB (version 5.0): Escherichia coli K-12 transcriptional regulatory network, operon organization, and growth conditions. Nucleic acids research 34, D394–397 (2006).

43 Dennis, G. et al. DAVID: Database for Annotation, Visualization, and Integrated Discovery. Genome Biology 4, P3 (2003). 10.1186/gb-2003-4-5-p3

44 Szklarczyk, D. et al. The STRING database in 2023: protein-protein association networks and functional enrichment analyses for any sequenced genome of interest. Nucleic acids research 51, D638–D646 (2023).

45 Deatherage, D. E. & Barrick, J. E. Identification of mutations in laboratory-evolved microbes from next-generation sequencing data using breseq. Methods Mol Biol 1151, 165–188 (2014). 10.1007/978-1-4939-0554-6_12

46 Datsenko, K. A. & Wanner, B. L. One-step inactivation of chromosomal genes in Escherichia coli K-12 using PCR products. Proceedings of the National Academy of Sciences of the United States of America 97, 6640–6645 (2000).

47 Thomason, L. C., Costantino, N. & Court, D. L. Genome Manipulation by P1 Transduction. Current Protocols in Molecular Biology 79, 1.17.11–11.17.18 (2007). 10.1002/0471142727.mb0117s79

48 Lukey, M. J. et al. How Escherichia coli is equipped to oxidize hydrogen under different redox conditions. The Journal of biological chemistry 285, 3928–3938 (2010).

49 Sawers, R. G., Ballantine, S. P. & Boxer, D. H. Differential expression of hydrogenase isoenzymes in Escherichia coli K-12: evidence for a third isoenzyme. Journal of bacteriology 164, 1324–1331 (1985).

50 Chang, L., Wei, L. I., Audia, J. P., Morton, R. A. & Schellhorn, H. E. Expression of the Escherichia coli NRZ nitrate reductase is highly growth phase dependent and is controlled by RpoS, the alternative vegetative sigma factor. Molecular microbiology 34, 756–766 (1999).

51 Blasco, F. et al. The coordination and function of the redox centres of the membrane-bound nitrate reductases. Cellular and molecular life sciences : CMLS 58, 179–193 (2001).

52 Weiner, J. H., Rothery, R. A., Sambasivarao, D. & Trieber, C. A. Molecular analysis of dimethylsulfoxide reductase: a complex iron-sulfur molybdoenzyme of Escherichia coli. Biochimica et Biophysica Acta (BBA) - Bioenergetics 1102, 1–18 (1992). 10.1016/0005-2728(92)90059-B

53 Weiner, J. H., MacIsaac, D. P., Bishop, R. E. & Bilous, P. T. Purification and properties of Escherichia coli dimethyl sulfoxide reductase, an iron-sulfur molybdoenzyme with broad substrate specificity. Journal of bacteriology 170, 1505–1510 (1988).

54 Chan, C. S., Chang, L., Rommens, K. L. & Turner, R. J. Differential Interactions between Tat-specific redox enzyme peptides and their chaperones. Journal of bacteriology 191, 2091–2101 (2009).

55 Guymer, D., Maillard, J. & Sargent, F. A genetic analysis of in vivo selenate reduction by Salmonella enterica serovar Typhimurium LT2 and Escherichia coli K12. Archives of microbiology 191, 519–528 (2009).

56 Constantinidou, C. et al. A reassessment of the FNR regulon and transcriptomic analysis of the effects of nitrate, nitrite, NarXL, and NarQP as Escherichia coli K12 adapts from aerobic to anaerobic growth. The Journal of biological chemistry 281, 4802–4815 (2006).

57 Wu, L. F. et al. Nickel deficiency gives rise to the defective hydrogenase phenotype of hydC and fnr mutants in Escherichia coli. Molecular microbiology 3, 1709–1718 (1989).

58 Eitinger, T. & Mandrand-Berthelot, M. A. Nickel transport systems in microorganisms. Archives of microbiology 173, 1–9 (2000).

59 Leitch, S., Bradley, M. J., Rowe, J. L., Chivers, P. T. & Maroney, M. J. Nickel-Specific Response in the Transcriptional Regulator, Escherichia coli NikR. Journal of the American Chemical Society 129, 5085–5095 (2007). 10.1021/ja068505y

60 Iobbi-Nivol, C. & Leimkühler, S. Molybdenum enzymes, their maturation and molybdenum cofactor biosynthesis in Escherichia coli. Biochimica et biophysica acta 1827, 1086–1101 (2013).

61 González-González, A., Hug, S. M., Rodríguez-Verdugo, A., Patel, J. S. & Gaut, B. S. Adaptive Mutations in RNA Polymerase and the Transcriptional Terminator Rho Have Similar Effects on Escherichia coli Gene Expression. Molecular biology and evolution 34, 2839–2855 (2017).

62 González-González, A., Batarseh, T. N., Rodríguez-Verdugo, A. & Gaut, B. S. Patterns of Fitness and Gene Expression Epistasis Generated by Beneficial Mutations in the rho and rpoB Genes of Escherichia coli during High-Temperature Adaptation. Molecular Biology and Evolution 41 (2024). 10.1093/molbev/msae187

63 Cardinale, C. J. et al. Termination Factor Rho and Its Cofactors NusA and NusG Silence Foreign DNA in *E. coli*. Science 320, 935–938 (2008). doi:10.1126/science.1152763

64 Peters, J. M. et al. Rho directs widespread termination of intragenic and stable RNA transcription. Proceedings of the National Academy of Sciences 106, 15406–15411 (2009). doi:10.1073/pnas.0903846106

65 Reizer, J. et al. Novel phosphotransferase-encoding genes revealed by analysis of the Escherichia coli genome: a chimeric gene encoding an Enzyme I homologue that possesses a putative sensory transduction domain. Gene 181, 103–108 (1996). 10.1016/S0378-1119(96)00481-7

66 Jones, D. H. A., Christopher, F., Franklin, H. & Thomas, C. M. Molecular analysis of the operon which encodes the RNA polymerase sigma factor σ54 of Escherichia coli. Microbiology 140, 1035–1043 (1994). 10.1099/13500872-140-5-1035

67 Powell, B. S. et al. Novel proteins of the phosphotransferase system encoded within the rpoN operon of Escherichia coli. Enzyme IIANtr affects growth on organic nitrogen and the conditional lethality of an erats mutant. The Journal of biological chemistry 270, 4822–4839 (1995).

68 Lee, J., Park, Y. H., Kim, Y. R., Seok, Y. J. & Lee, C. R. Dephosphorylated NPr is involved in an envelope stress response of Escherichia coli. Microbiology (Reading, England) 161, 1113-1123 (2015).

69 Mura, U. & Stadtman, E. R. Glutamine synthetase adenylylation in permeabilized cells of Escherichia coli. The Journal of biological chemistry 256, 13014–13021 (1981).

70 van Heeswijk, W. C., Westerhoff, H. V. & Boogerd, F. C. Nitrogen assimilation in Escherichia coli: putting molecular data into a systems perspective. Microbiology and molecular biology reviews : MMBR 77, 628–695 (2013).

71 Matsumoto, T. et al. First description of a clinical glutamine-dependent Escherichia coli with a missense mutation in the glnA. Journal of Infection and Chemotherapy 28, 1513–1518 (2022). 10.1016/j.jiac.2022.07.022

72 Aurass, P. et al. glnA Truncation in Salmonella enterica Results in a Small Colony Variant Phenotype, Attenuated Host Cell Entry, and Reduced Expression of Flagellin and SPI-1-Associated Effector Genes. Applied and environmental microbiology 84 (2018).

73 Bowlin, M. Q., Long, A. R., Huffines, J. T. & Gray, M. J. The role of nitrogen-responsive regulators in controlling inorganic polyphosphate synthesis in Escherichia coli. Microbiology 168 (2022). 10.1099/mic.0.001185

74 Brown, D. R., Barton, G., Pan, Z., Buck, M. & Wigneshweraraj, S. Nitrogen stress response and stringent response are coupled in Escherichia coli. Nature Communications 5, 4115 (2014). 10.1038/ncomms5115

75 Sanchuki, H. B. et al. Dynamics of the Escherichia coli proteome in response to nitrogen starvation and entry into the stationary phase. Biochimica et biophysica acta. Proteins and proteomics 1865, 344–352 (2017).

76 Schneider, B., Kiupakis, A. & Reitzer, L. Arginine Catabolism and the Arginine Succinyltransferase Pathway in Escherichia coli. Journal of Bacteriology 180, 4278–4286 (1998). 10.1128/jb.180.16.4278-4286.1998

77 De Biase, D. & Pennacchietti, E. Glutamate decarboxylase-dependent acid resistance in orally acquired bacteria: function, distribution and biomedical implications of the gadBC operon. Molecular Microbiology 86, 770–786 (2012). 10.1111/mmi.12020

78 Mittal, M., Singh, A. K. & Kumaran, S. Structural and biochemical characterization of ligand recognition by CysB, the master regulator of sulfate metabolism. Biochimie 142, 112–124 (2017). 10.1016/j.biochi.2017.08.011

79 Gyaneshwar, P. et al. Sulfur and Nitrogen Limitation in Escherichia coli K-12: Specific Homeostatic Responses. Journal of Bacteriology 187, 1074–1090 (2005). 10.1128/jb.187.3.1074-1090.2005

80 Solmi, L. et al. Polyamine-mediated mechanisms contribute to oxidative stress tolerance in Pseudomonas syringae. Scientific Reports 13, 4279 (2023). 10.1038/s41598-023-31239-x

81 Igarashi, K. & Kashiwagi, K. Effects of polyamines on protein synthesis and growth of Escherichia coli. Journal of Biological Chemistry 293, 18702–18709 (2018). 10.1074/jbc.TM118.003465

82 Chattopadhyay, M. K. & Tabor, H. Polyamines Are Critical for the Induction of the Glutamate Decarboxylase-dependent Acid Resistance System in Escherichia coli *. Journal of Biological Chemistry 288, 33559–33570 (2013). 10.1074/jbc.M113.510552

83 Yayanos, A. & Chastain, R. in Proc 8th Int Symp Microb Ecol.

84 Campanaro, S. et al. Laterally transferred elements and high pressure adaptation in Photobacterium profundum strains. BMC Genomics 6, 122 (2005). 10.1186/1471-2164-6-122

85 Vezzi, A. et al. Life at depth: Photobacterium profundum genome sequence and expression analysis. *Science (New York*, N.Y.) 307, 1459–1461 (2005).

86 Le Bihan, T., Rayner, J., Roy, M. M. & Spagnolo, L. Photobacterium profundum under Pressure: A MS-Based Label-Free Quantitative Proteomics Study. PLOS ONE 8, e60897 (2013). 10.1371/journal.pone.0060897

87 Pradel, N. et al. The first genomic and proteomic characterization of a deep-sea sulfate reducer: insights into the piezophilic lifestyle of Desulfovibrio piezophilus. PloS one 8, e55130 (2013).

88 Amrani, A. et al. Deciphering the adaptation strategies of Desulfovibrio piezophilus to hydrostatic pressure through metabolic and transcriptional analyses. Environmental microbiology reports 8, 520–526 (2016).

89 Amrani, A. et al. Transcriptomics Reveal Several Gene Expression Patterns in the Piezophile Desulfovibrio hydrothermalis in Response to Hydrostatic Pressure. PLOS ONE 9, e106831 (2014). 10.1371/journal.pone.0106831

90 Gaussier, H. et al. Glutamate optimizes enzymatic activity under high hydrostatic pressure in Desulfovibrio species: effects on the ubiquitous thioredoxin system. Extremophiles : life under extreme conditions 25, 385–392 (2021).

91 Wang, H., Zhang, Y., Bartlett, D. H. & Xiao, X. Transcriptomic Analysis Reveals Common Adaptation Mechanisms Under Different Stresses for Moderately Piezophilic Bacteria. Microbial ecology 81, 617–629 (2021).

92 Fenouil, R. et al. Adaptation Strategies to High Hydrostatic Pressures in Pseudothermotoga species Revealed by Transcriptional Analyses. Microorganisms 11, 773 (2023).

93 Martin, D. D., Bartlett, D. H. & Roberts, M. F. Solute accumulation in the deep-sea bacterium Photobacterium profundum. Extremophiles : life under extreme conditions 6, 507–514 (2002).

94 Avagyan, S., Vasilchuk, D. & Makhatadze, G. I. Protein adaptation to high hydrostatic pressure: Computational analysis of the structural proteome. Proteins 88, 584–592 (2020).

95 Manisegaran, M., Bornemann, S., Kiesel, I. & Winter, R. Effects of the deep-sea osmolyte TMAO on the temperature and pressure dependent structure and phase behavior of lipid membranes. Physical Chemistry Chemical Physics 21, 18533–18540 (2019). 10.1039/c9cp03812d

96 Avagyan, S., Vasilchuk, D. & Makhatadze, G. I. Protein adaptation to high hydrostatic pressure: Computational analysis of the structural proteome. Proteins: Structure, Function, and Bioinformatics 88, 584–592 (2020). 10.1002/prot.25839

97 Yancey, P. H. Cellular responses in marine animals to hydrostatic pressure. Journal of Experimental Zoology Part A: Ecological and Integrative Physiology 333, 398–420 (2020). 10.1002/jez.2354

98 Laurent, H., Youngs, T. G. A., Headen, T. F., Soper, A. K. & Dougan, L. The ability of trimethylamine N-oxide to resist pressure induced perturbations to water structure. Communications Chemistry 5, 116 (2022). 10.1038/s42004-022-00726-z

99 Samerotte, Athena L., Drazen, Jeffrey C., Brand, Garth L., Seibel, Brad A. & Yancey, Paul H. Correlation of Trimethylamine Oxide and Habitat Depth within and among Species of Teleost Fish: An Analysis of Causation. Physiological and Biochemical Zoology 80, 197–208 (2007). 10.1086/510566

100 Downing, A. B., Wallace, G. T. & Yancey, P. H. Organic osmolytes of amphipods from littoral to hadal zones: Increases with depth in trimethylamine N-oxide, scyllo-inositol and other potential pressure counteractants. Deep Sea Research Part I: Oceanographic Research Papers 138, 1–10 (2018). 10.1016/j.dsr.2018.05.008

101 Yancey, P. H., Gerringer, M. E., Drazen, J. C., Rowden, A. A. & Jamieson, A. Marine fish may be biochemically constrained from inhabiting the deepest ocean depths. Proceedings of the National Academy of Sciences 111, 4461–4465 (2014). doi:10.1073/pnas.1322003111

102 Reitzer, L. Nitrogen Assimilation and Global Regulation in Escherichia coli. Annual Review of Microbiology 57, 155–176 (2003). 10.1146/annurev.micro.57.030502.090820

103 Zimmer, D. P. et al. Nitrogen regulatory protein C-controlled genes of *Escherichia coli*: Scavenging as a defense against nitrogen limitation. Proceedings of the National Academy of Sciences 97, 14674–14679 (2000). doi:10.1073/pnas.97.26.14674

104 Goss, T. J., Perez-Matos, A. & Bender, R. A. Roles of glutamate synthase, gltBD, and gltF in nitrogen metabolism of Escherichia coli and Klebsiella aerogenes. Journal of bacteriology 183, 6607–6619 (2001).

105 Ikegami, A., Nakasone, K., Kato, C., Usami, R. & Horikoshi, K. Structural analysis of the ntrBC genes of deep-sea piezophilic Shewanella violacea. Bioscience, biotechnology, and biochemistry 64, 915–918 (2000).

106 Nakasone, K. et al. Transcriptional regulation under pressure conditions by RNA polymerase sigma54 factor with a two-component regulatory system in Shewanella violacea. Extremophiles : life under extreme conditions 6, 89–95 (2002).

107 Lee, C. R. et al. Reciprocal regulation of the autophosphorylation of enzyme INtr by glutamine and α-ketoglutarate in Escherichia coli. Molecular microbiology 88, 473–485 (2013).

108 Kim, H. J., Lee, C. R., Kim, M., Peterkofsky, A. & Seok, Y. J. Dephosphorylated NPr of the nitrogen PTS regulates lipid A biosynthesis by direct interaction with LpxD. Biochemical and biophysical research communications 409, 556–561 (2011).

109 Lee, C.-R., Cho, S.-H., Yoon, M.-J., Peterkofsky, A. & Seok, Y.-J. *Escherichia coli* enzyme IIA^Ntr^ regulates the K^+^ transporter TrkA. Proceedings of the National Academy of Sciences 104, 4124–4129 (2007). doi:10.1073/pnas.0609897104

110 Dinnbier, U., Limpinsel, E., Schmid, R. & Bakker, E. P. Transient accumulation of potassium glutamate and its replacement by trehalose during adaptation of growing cells of Escherichia coli K-12 to elevated sodium chloride concentrations. Archives of Microbiology 150, 348–357 (1988). 10.1007/BF00408306

111 McLaggan, D., Naprstek, J., Buurman, E. T. & Epstein, W. Interdependence of K+ and glutamate accumulation during osmotic adaptation of Escherichia coli. Journal of Biological Chemistry 269, 1911–1917 (1994). 10.1016/S0021-9258(17)42113-2

112 Gänzle, M. G. & Vogel, R. F. On-line fluorescence determination of pressure mediated outer membrane damage in Escherichia coli. Syst Appl Microbiol 24, 477–485 (2001). 10.1078/0723-2020-00069

113 Gänzle, M. & Liu, Y. Mechanisms of pressure-mediated cell death and injury in Escherichia coli: from fundamentals to food applications. Frontiers in Microbiology Volume 6 - 2015 (2015). 10.3389/fmicb.2015.00599

114 Black, S. L., Dawson, A., Ward, F. B. & Allen, R. J. Genes Required for Growth at High Hydrostatic Pressure in Escherichia coli K-12 Identified by Genome-Wide Screening. PLOS ONE 8, e73995 (2013). 10.1371/journal.pone.0073995

115 Yang, N., Lv, Y., Ji, M., Wu, S. & Zhang, Y. High hydrostatic pressure stimulates microbial nitrate reduction in hadal trench sediments under oxic conditions. Nature Communications 15, 2473 (2024). 10.1038/s41467-024-46897-2

116 Smedile, F. et al. Adaptations to high pressure of Nautilia sp. strain PV-1, a piezophilic Campylobacterium (aka Epsilonproteobacterium) isolated from a deep-sea hydrothermal vent. Environmental microbiology 24, 6164–6183 (2022).

117 Qiu, X. & Tang, X. Metabolic adaptations of Shewanella eurypsychrophilus YLB-09 for survival in the high-pressure environment of the deep sea. Frontiers in Microbiology Volume 15 - 2024 (2024). 10.3389/fmicb.2024.1467153

118 Zhang, S. D. et al. Genomic and physiological analysis reveals versatile metabolic capacity of deep-sea Photobacterium phosphoreum ANT-2200. Extremophiles : life under extreme conditions 20, 301–310 (2016).

119 Li, X.-G. et al. Pressure-Regulated Gene Expression and Enzymatic Activity of the Two Periplasmic Nitrate Reductases in the Deep-Sea Bacterium Shewanella piezotolerans WP3. Frontiers in Microbiology Volume 9 - 2018 (2018). 10.3389/fmicb.2018.03173

120 Yin, Q.-J. et al. High Hydrostatic Pressure Inducible Trimethylamine N-Oxide Reductase Improves the Pressure Tolerance of Piezosensitive Bacteria Vibrio fluvialis. Frontiers in Microbiology Volume 8 **-** 2017 (2018). 10.3389/fmicb.2017.02646

121 Liu, N. et al. The TorRS two component system regulates expression of TMAO reductase in response to high hydrostatic pressure in Vibrio fluvialis. Frontiers in Microbiology Volume 14 - 2023 (2023). 10.3389/fmicb.2023.1291578

122 Jiao, Z.-X. et al. High hydrostatic pressure enhanced the growth of deep-sea Thermococcus aciditolerans by promoting the reduction of elemental sulfur. Frontiers in Microbiology Volume 16 - 2025 (2025). 10.3389/fmicb.2025.1643593

123 Sawers, G. & Suppmann, B. Anaerobic induction of pyruvate formate-lyase gene expression is mediated by the ArcA and FNR proteins. Journal of Bacteriology 174, 3474–3478 (1992). doi:10.1128/jb.174.11.3474-3478.1992

124 Cole, J. A. Reassessment of the role of the Fnr transcriptional activator protein in the expression of formate hydrogenlyase activity of Escherichia coli K-12. FEMS Microbiology Letters 55, 169–174 (1988). 10.1111/j.1574-6968.1988.tb13928.x

125 Messenger, S. L. & Green, J. FNR-mediated regulation of hyp expression in Escherichia coli. FEMS Microbiology Letters 228, 81–86 (2003). 10.1016/s0378-1097(03)00726-2

126 León-Zayas, R. et al. Single cells within the Puerto Rico trench suggest hadal adaptation of microbial lineages. Applied and environmental microbiology 81, 8265–8276 (2015).

127 Vannier, P., Michoud, G., Oger, P., Marteinsson, V. & Jebbar, M. Genome expression of Thermococcus barophilus and Thermococcus kodakarensis in response to different hydrostatic pressure conditions. Res Microbiol 166, 717–725 (2015). 10.1016/j.resmic.2015.07.006

128 Michoud, G. & Jebbar, M. High hydrostatic pressure adaptive strategies in an obligate piezophile Pyrococcus yayanosii. Scientific reports 6, 27289 (2016).

129 Schlensog, V. & Böck, A. Identification and sequence analysis of the gene encoding the transcriptional activator of the formate hydrogenlyase system of Escherichia coli. Molecular Microbiology 4, 1319–1327 (1990). 10.1111/j.1365-2958.1990.tb00711.x

130 Hopper, S. et al. Regulated expression in vitro of genes coding for formate hydrogenlyase components of Escherichia coli. Journal of Biological Chemistry 269, 19597–19604 (1994). 10.1016/S0021-9258(17)32211-1

131 Atkinson, M. R., Blauwkamp, T. A., Bondarenko, V., Studitsky, V. & Ninfa, A. J. Activation of the *glnA*, *glnK*, and *nac* Promoters as *Escherichia coli* Undergoes the Transition from Nitrogen Excess Growth to Nitrogen Starvation. Journal of Bacteriology 184, 5358–5363 (2002). doi:10.1128/jb.184.19.5358-5363.2002

132 Jaworowski, A., Mayo, G., Shaw, D. C., Campbell, H. D. & Young, I. G. Characterization of the respiratory NADH dehydrogenase of Escherichia coli and reconstitution of NADH oxidase in ndh mutant membrane vesicles. Biochemistry 20, 3621–3628 (1981).

133 Young, I. G., Rogers, B. L., Campbell, H. D., Jaworowski, A. & Shaw, D. C. Nucleotide sequence coding for the respiratory NADH dehydrogenase of Escherichia coli. UUG initiation codon. European journal of biochemistry 116, 165–170 (1981).

134 Yagi, T. Bacterial NADH-quinone oxidoreductases. Journal of bioenergetics and biomembranes 23, 211–225 (1991).

135 Leif, H., Sled, V. D., Ohnishi, T., Weiss, H. & Friedrich, T. Isolation and characterization of the proton-translocating NADH: ubiquinone oxidoreductase from Escherichia coli. European journal of biochemistry 230, 538–548 (1995).

136 Campanaro, S. et al. The transcriptional landscape of the deep-sea bacterium Photobacterium profundum in both a toxR mutant and its parental strain. BMC Genomics 13, 567 (2012). 10.1186/1471-2164-13-567

137 Li, A. Q. et al. Piezophilic Phenotype Is Growth Condition Dependent and Correlated with the Regulation of Two Sets of ATPase in Deep-Sea Piezophilic Bacterium Photobacterium profundum SS9. Microorganisms 11 (2023).

138 Poole, R. K. & Cook, G. M. Redundancy of aerobic respiratory chains in bacteria? Routes, reasons and regulation. Advances in microbial physiology 43, 165–224 (2000).

139 Chikuma, S., Kasahara, R., Kato, C. & Tamegai, H. Bacterial adaptation to high pressure: a respiratory system in the deep-sea bacterium Shewanella violacea DSS12. FEMS microbiology letters 267, 108–112 (2007).

140 Souzu, H. Fluorescence polarization studies on Escherichia coli membrane stability and its relation to the resistance of the cell to freeze-thawing. II. Stabilization of the membranes by polyamines. Biochimica et Biophysica Acta (BBA) - Biomembranes 861, 361–367 (1986). 10.1016/0005-2736(86)90439-6

141 Tang, X. et al. Phylogenomic analysis reveals a two-stage process of the evolutionary transition of Shewanella from the upper ocean to the hadal zone. Environmental Microbiology 23, 744–756 (2021). 10.1111/1462-2920.15162

142 DeLong, E. F. et al. Community Genomics Among Stratified Microbial Assemblages in the Ocean’s Interior. Science 311, 496–503 (2006). doi:10.1126/science.1120250

143 Wang, H.-l. & Sun, L. Comparative metagenomics reveals insights into the deep-sea adaptation mechanism of the microorganisms in Iheya hydrothermal fields. World Journal of Microbiology and Biotechnology 33, 86 (2017). 10.1007/s11274-017-2255-0

144 Singh, P., Raghukumar, C., Verma, A. K. & Meena, R. M. Differentially expressed genes under simulated deep-sea conditions in the psychrotolerant yeast Cryptococcus sp. NIOCC#PY13. Extremophiles 16, 777–785 (2012). 10.1007/s00792-012-0474-8

