## Supplementary Figures for "Altered nitrogen regulation and FNR-dependent metabolism contribute to pressure tolerant growth in adaptive laboratory evolved *Escherichia coli*"

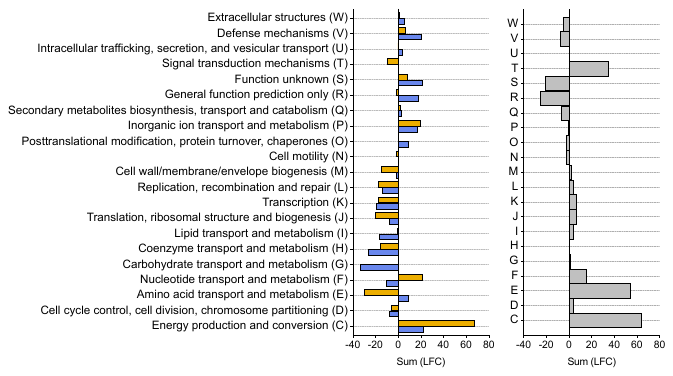

Supplementary Figure 1: On the left, summed log_2_ fold change (LFC) of all DEPs categorized by COG function when comparing AN62 at 45 MPa versus AN62 at 0.1 MPa (yellow) and the same condition comparison with MG1655 (blue). On the right, grey bars show sum LFC of DEPs when comparing AN62 versus MG1655 at 45 MPa.

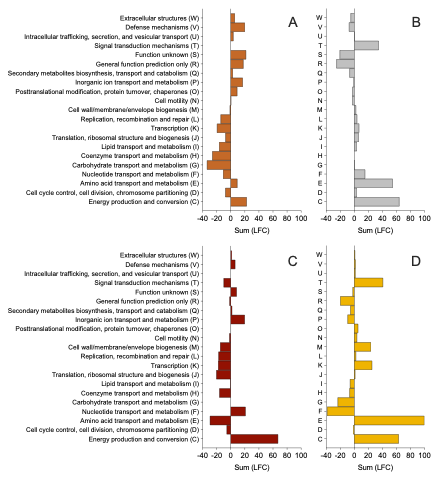

Supplementary Figure 2: Summed log_2_ fold change (LFC) of all DEPs categorized by COG identifier for the following comparisons:

MG1655 at 45 MPa versus MG1655 at 0.1 MPa (A, orange),

AN62 at 45 MPa versus MG1655 at 45 MPa (B, grey),

AN62 at 45 MPa versus AN62 at 0.1 MPa (C, red), and

AN62 at 0.1 MPa versus MG1655 at 0.1 MPa (D, yellow). Positive values in panels A and C show protein categories upregulated at high pressure for each strain and positive values in panels B and D show proteins categories upregulated in AN62 compared to MG1655.

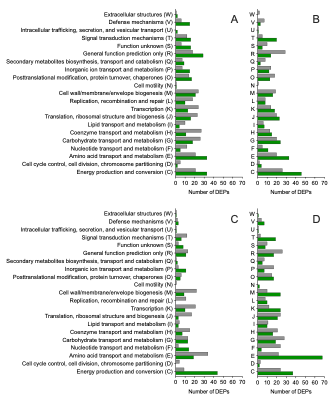

Supplementary Figure 3: Number of all DEPs categorized by COG identifier corresponding to summed LFC values from Supplementary Figure 1. Green bars indicate upregulated proteins and grey bars indicate downregulated proteins for the following comparisons:

MG1655 at 45 MPa versus MG1655 at 0.1 MPa (A),

AN62 at 45 MPa versus MG1655 at 45 MPa (B),

AN62 at 45 MPa versus AN62 at 0.1 MPa (C), and

AN62 at 0.1 MPa versus MG1655 at 0.1 MPa (D).

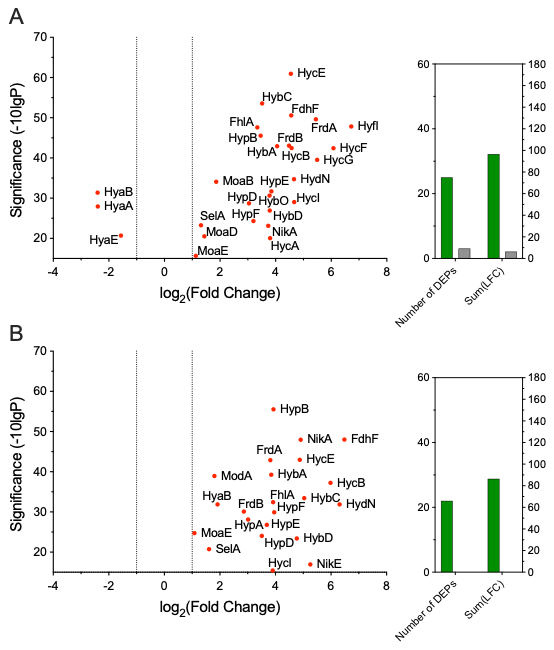

Supplementary Figure 4: Select DEPs involved in hydrogen production, cofactor biosynthesis, and molybdenum and nickel transport. Volcano plots show DEPs when comparing (A) AN62 at 0.1 MPa compared to MG1655 at 0.1 MPa and (B) AN62 at 45 MPa compared to MG1655 at 45 MPa. Plots on the right show the count (left y-axis) and sum of log_2_ fold change (right y-axis) of upregulated (green) and downregulated (grey) proteins.

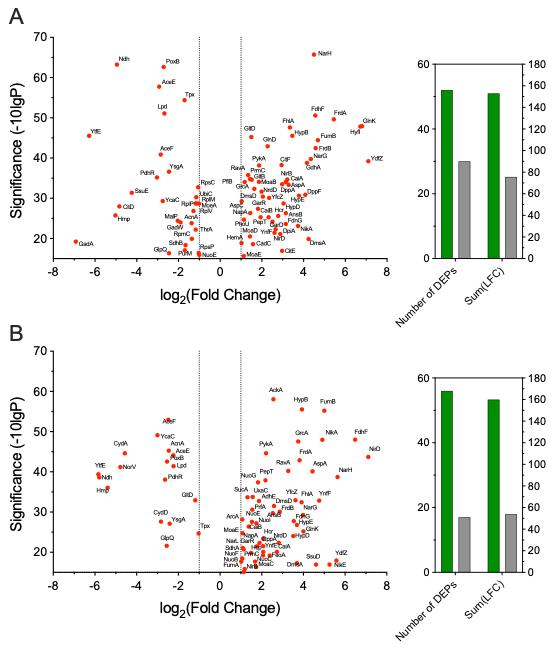

Supplementary Figure 5: DEPs encoded by FNR regulated genes assigned using Regulon DB. Volcano plots show DEPs when comparing (A) AN62 at 0.1 MPa compared to MG1655 at 0.1 MPa and (B) AN62 at 45 MPa compared to MG1655 at 45 MPa. Plots on the right show the count (left y-axis) and sum of log_2_ fold change (right y-axis) of upregulated (green) and downregulated (grey) proteins.

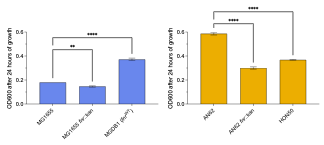

Supplementary Figure 6: Restoration of the wild-type *fnr* allele enhances growth in the MG1655 ancestor (MGDB1), whereas deletion of *fnr* or replacement with the mutant MG1655 *fnr* allele in AN62 (HON50) reduces growth. Bulb cultures were incubated at 45 MPa for 24-hours followed by measurement of OD600 (y-axis). Bars represent the mean of three biological replicates from two independent experiments, and error bars indicate standard deviation. OD600 values was compared among AN62, AN62 *fnr*::kan, and HON50 using an ordinary one-way ANOVA followed by Dunnett’s multiple-comparisons test (**, *P* ≤0.01; ****, *P* ≤0.0001).

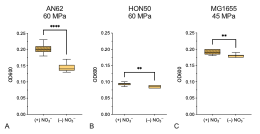

Supplementary Figure 7: OD600 (y-axis) of (A) AN62 and (B) HON50 (AN62 *fnr*^MG^) bulb cultures at 60 MPa, and (C) MG1655 bulb cultures at 45 MPa after 24 hours of growth with (+ NO_3_^–^; striped boxes) or without (– NO_3_^–^) 10 mM sodium nitrate. Box and whisker plots show the distribution of nine biological replicates from two independent experiments. OD600 values were compared using a two-tailed unpaired *t*-test with Welch’s correction (**, *P* ≤0.01; ****, *P* ≤0.0001). Cells were grown in HGLB and incubated at 37˚C.

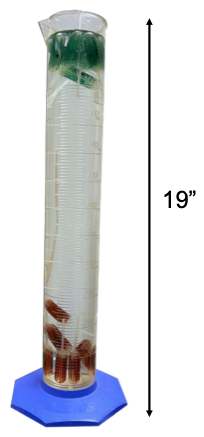

Supplementary Figure 8: AN62 bulb cultures (green) produce gas bubbles and float, whereas MG1655 cultures (brown) do not. Bulb cultures were suspended in water in a 1 L graduated cylinder, incubated for 24 hours at 37˚C in HGLB, and then imaged.

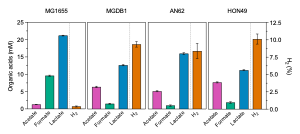

Supplementary Figure 9: Organic acids (left y-axis) and H_2_ headspace composition (right y-axis) of MG1655, MGDB1 (MG1655; *fnr*^WT^), AN62, and HON49 (MG1655 *glnA*^AN62^ *ptsP*^AN62^ *rho*^AN62^ *rpoB*^AN62^ *fnr*^WT^) cultures grown at 0.1 MPa in Hungate tubes at 37˚C in HGLB. Bars represent the mean of three biological replicates and error bars show the standard deviation.

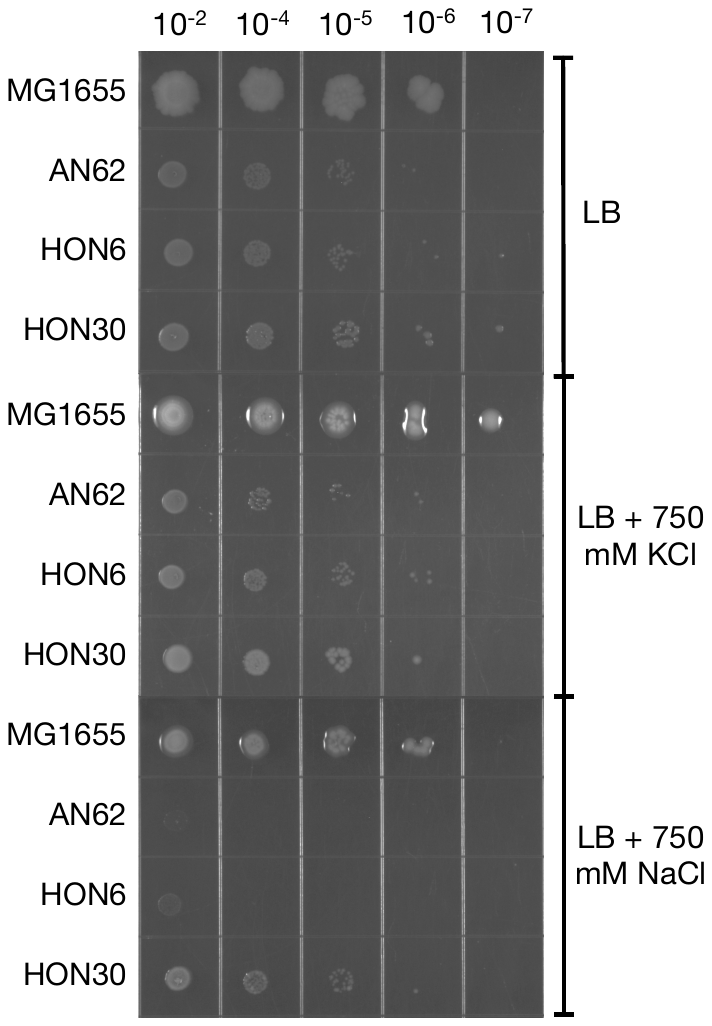

Supplementary Figure 10: Effect of potassium chloride stress on MG1655, AN62, HON6 (AN62 *ptsP*^WT^), and HON30 (MG1655 *glnA*^AN62^ *ptsP*^AN62^). Overnight aerobic cultures grown in LB at 37˚C were serially diluted and 2 µL were spotted onto LB (top) and LB + 750 mM potassium chloride agar plates. Plates were incubated at 37˚C and imaged after 24 to 72 hours of incubation. Dilution factors are indicated at the very top of the figure. For the full genotypes of strains HON6 and HON30, see Table 3.

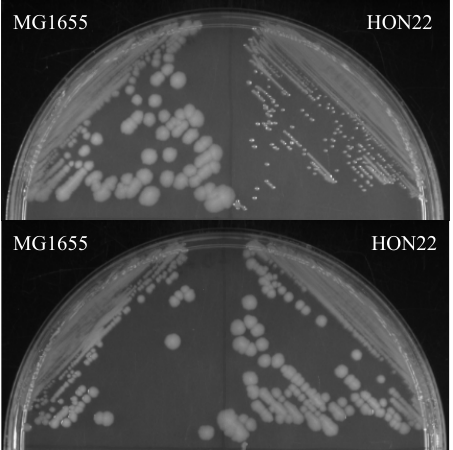

Supplementary Figure 11: Colony growth phenotypes of the ancestral *E. coli* MG1655 strain (left side) compared to strain HON22 (right side; MG1655 *glnA*^AN62^) grown on LB (top) and LB + 2 mM L-glutamine (bottom). Plates were incubated at 37˚C for 24 hours and imaged.

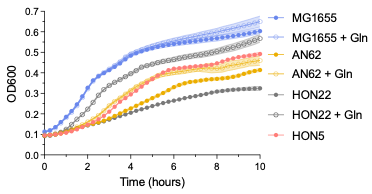

Supplementary Figure 12: OD600 (y-axis) over time of (blue) MG1655, (yellow) AN62, (grey) HON22, and (pink) HON5 grown in LB and incubated at 37˚C with shaking at atmospheric pressure. Open circles indicate addition of 2 mM L-glutamine (+ Gln). Points show the average of at least three biological replicates from two to three independently transduced clones for each mutant strain, and the shaded area indicates the standard deviation.

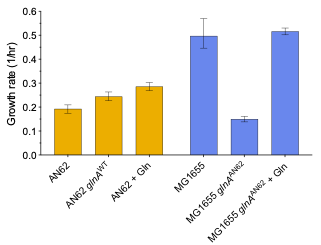

Supplementary Figure 13: Growth rate (y-axis) of AN62, MG1655, and *glnA* mutants grown shaking at 37˚C at atmospheric pressure. +Gln indicates L-glutamine addition to a final concentration of 2 mM. Bars represent the mean growth rate, and error bars indicate upper and lower limits across three biological replicates of two to three independently P1 transduced clones per strain from two independent experiments.

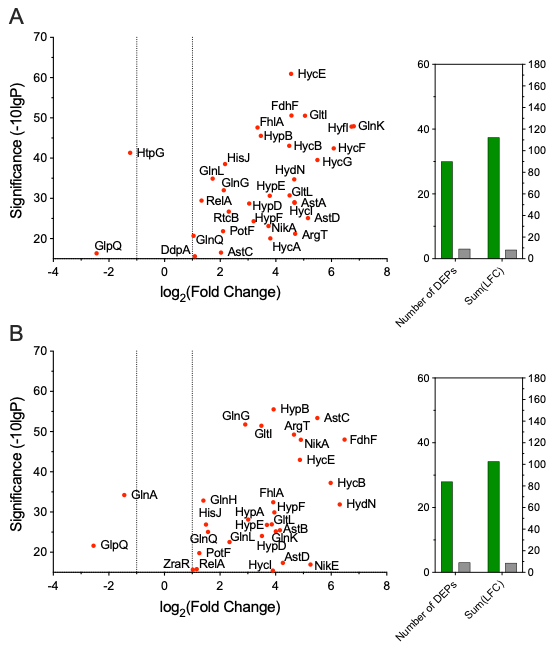

Supplementary Figure 14: DEPs encoded by RpoN regulated genes identified using Regulon DB. Volcano plots show DEPs when comparing (A) AN62 at 0.1 MPa compared to MG1655 at 0.1 MPa and (B) AN62 at 45 MPa compared to MG1655 at 45 MPa. Plots on the right show the count (left y-axis) and sum of log_2_ fold change (right y-axis) of upregulated (green) and downregulated (grey) proteins.

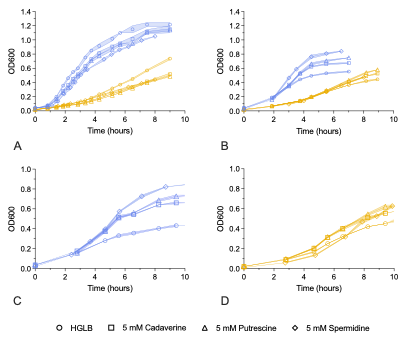

Supplementary Figure 15: Polyamine supplementation differentially affects growth of MG1655 and AN62 across aeration and pressure conditions. Growth of (purple) MG1655 and (orange) AN62 in HGLB or HGLB supplemented with polyamines (open shapes). Cultures were grown at 37˚C under (A) aerobic shaking conditions, in (B) sealed bulb cultures at 0.1 MPa, or in sealed bulb cultures at 20 MPa for (C) MG1655 and (D) AN62. Points represent the mean OD600 of three biological replicates, and shaded regions indicate the standard deviation.

| **Primer name:** | **Sequence (5’→3’):** |
| --- | --- |
| Gene specific primers: | |
| ptsP_Ck_F | CAGAGATGAAATCGACCCG |
| ptsP_Ck_R | CATCGGTCTTTATCGCACTG |
| glnA_Ck_F | GTCCAGATCCAGTTCGTTCA |
| glnA_Ck_R | CTGTTCGATGACATCCGTTT |
| rho_Ck_F | CTGAAGCAGCACGCAAAG |
| rho_Ck_R | GGTTCGTCAAAGGTAGAAGC |
| rpoB_Ck_F | AACTAACGACCGTCTGAGC |
| rpoB_Ck_R | ACGTTTGTGCGTAATCTCAG |
| cysB_Ck_F | GATGGCGTCTAAGTGGATGG |
| cysB_Ck_R | CGAATCGTCTCCAGTGAATAATTC |
| prs_Ck_F | AATAGCCAACGCCATCGC |
| prs_Ck_R | TCGTGACTGCGTACTGGT |
| acpP_Ck_F | ACTTTGCATGTGAACGGC |
| acpP_Ck_R | CACGACGCTTAGACACGT |
| uspC_Ck_F | AATCGAAATGGGATGTTGCG |
| uspC_Ck_R | GGTCGGAAGCGAGAGTAA |
| glyY_Ck_F | GCTAAATTGAACGTCTTGCTG |
| glyY_Ck_R | ATTCACCGTGCGAAGTTTC |
| fimH_Ck_F | CCACGGCTACCTTCACTC |
| fimH_Ck_R | GCCAATAGGGATAGCGGTAC |
| yfcD_Ck_F | cgaagggaccgtgagaga |
| yfcD_Ck_R | gaacgatgtgctggtgtacg |
| ycdX_Ck_F | tgtggagtacatttctcgca |
| ycdX_Ck_R | gctacctcacgacagttgt |
| ygcU_Ck_F | GCGTGATTACTCTCACACA |
| ygcU_Ck_R | CCACGTTACCTTCCAGATC |
| fecB_Ck_F | TTGCCAGCGTTTAACAATGC |
| fecB_Ck_R | ggtcgttgaagttctgatgtg |
| paaE_Ck_F | ttacgccgttgttactccat |
| paaE_Ck_R | gggtcagcaacaatactcgtt |
| fnr_Ck_F | gctcatcagacgcatcatct |
| fnr_Ck_R | ctgctgttaaggtttgcttagac |
| Knockout primers: | |
| ppdA_KO_F | TGGCCCTCGTCTTTTTTTCTCCTCGCTCCATACTGCCGGCGTGTAGGCTGGAGCTGCTTC |
| ppdA_KO_R | ATAGCAATCAACACTTCCAGCAGAGAAAAACCTTGCTCTTATGGGAATTAGCCATGGTCC |
| yihL_KO_F | GTAAGATGCTTCATCTGGTTTAAACCAAAAGGATTAAACAGTGTAGGCTGGAGCTGCTTC |
| yihL_KO_R | TAGAATCTTTCTTGCGTTATTTATTGTCACCATAAAACACATGGGAATTAGCCATGGTCC |
| rffG_KO_F | ATCAGCAGTATGTCGTCGATGCCAAAGGAGTCTGGCGCTGGTGTAGGCTGGAGCTGCTTC |
| rffG_KO_R | CCGCCAGGATAATACCTTTCATGTTTGCCTCCGCTGAAAAATGGGAATTAGCCATGGTCC |
| yjaZ_KO_F | ATTCGATACTATTCCTGTGTAACTTTCTTAAGGAACGAGAGTGTAGGCTGGAGCTGCTTC |
| yjaZ_KO_R | AGATAATTCTCTGGCGAAACCCACCTTAAGGTGGGTTTTGATGGGAATTAGCCATGGTCC |
| yciX_KO_F | CTTTTCTGGGTGGTTGTCGCACTGCTGATTTGGAAAGTGTGGGGATAACTGTGTAGGCTGGAGCTGCTTC |
| yciX_KO_R | TATTAAAAGCCCTTTAATTCATTAAAAATGGGTAATAAGAATGATGATAAATGGGAATTAGCCATGGTCC |
| ycgV_KO_F | GCGCACGCTAACAATTTTCAGCATCGTTTAAGGGCTTGTCTATCCCGCACGTGTAGGCTGGAGCTGCTTC |
| ycgV_KO_R | AAAATGACAAAATCCATAGACCCATAGTCTGGGTACTATATAGGAGTGGTATGGGAATTAGCCATGGTCC |
| araH_KO_F | GGCGGTTGGCTATGGTGGGAAAAAACGCTAAATTGTTGCAGAAAAAAGCAGTGTAGGCTGGAGCTGCTTC |
| araH_KO_R | CTTGCGATGCCTAAAGTCAGCCAGGCTGTTGCCTGAGTAAGGAGAGTATGATGGGAATTAGCCATGGTCC |
| yjeN_KO_F | ATCGTCTACCTGACGATAGGGCGTAAAGACAGGAAATGTTGTGTAGGCTGGAGCTGCTTC |
| yjeN_KO_R | ACAATAAACCAGATGCAGCATAAGACAAACATGCGCGCACATGGGAATTAGCCATGGTCC |
| ymdE_KO_F | gtaagatcagtgcctggcacacgcgtttgatggaagacggcgttcaggcagtgtaggctggagctgcttc |
| ymdE_KO_R | tatcagatttcgtttatcctgaaagcgaataaaagttaaataatcaggaaatgggaattagccatggtcc |
| ycfH_KO_F | cctgcaaccgggcgttgtgctaccggttcctcatctttaagagagacatcgtgtaggctggagctgcttc |
| ycfH_KO_R | gtgaactttactcgttttagccattaattacgagctttaaaaaaactcatatgggaattagccatggtcc |
| gntP_KO_F | taacatatcgcccaaaataacaacggttcaaccaggtaaggtaaaacgttgtgtaggctggagctgcttc |
| gntP_KO_R | tagactttgtcatcagtctgagcctgccattggcaggctctggtgtccttatgggaattagccatggtcc |
| yfcC_KO_F | cccactttgcatacttaccactttgttttgtgcaagggaatatttgcgctgtgtaggctggagctgcttc |
| yfcC_KO_R | actgaaacggcagaatgaaaaaagagccgcaattgcggctcttaacatttatgggaattagccatggtcc |
| ynaJ_KO_F | gtattgttacgtttaggtaacaagaaatttgtctgcacaaggattacatcgtgtaggctggagctgcttc |
| ynaJ_KO_F | acgactcttcaataactgacaaggcccgagttatcgggcctattttttacatgggaattagccatggtcc |
| yqcE_KO_F | GGGCGGCTTACTTTTCTCTTTTTTTTGTCTATTACAAATGGGAATACGATGTGTAGGCTGGAGCTGCTTC |
| yqcE_KO_R | CCCTATGATGTATTTTTTCGACATGATTTTTCTCCTGTAATTTTCCTGGCATGGGAATTAGCCATGGTCC |
| yjhU_KO_F | TAATCAATAAAATCCTGCCCCATATCTACATGGGGCAGTTGTTCATTCTTGTGTAGGCTGGAGCTGCTTC |
| yjhU_KO_R | TAAACAGGGTTAAGATGAGCATTTCCCCGGTTTAATACAGGTATACAAAAATGGGAATTAGCCATGGTCC |
| tynA_KO_F | CGCTCATAAGTAAAAAACGGCACCTGGTGCCGTTTTTTTGTCTGAAACAAGTGTAGGCTGGAGCTGCTTC |
| tynA_KO_R | CCCACAGAGCGCGGTTGCTAACAAGAACACAACATCTGACGAGGTTAATAATGGGAATTAGCCATGGTCC |
| fnr_KO_F | CTAAAAAGATGTTAAAATTGACAAATATCAATTACGGCTTGAGCAGACCTTGTAGGCTGGAGCTGCTTC |
| fnr_KO_R | TCAGAAAAATTTAATGATATGACAGAAGGATAGTGAGTTATGCGGAAAAAATGGGAATTAGCCATGGTCC |
| yifN_KO_F | TAGGGCCTCTATGGGCTACAAAGTCATTATCGGGGATGGTTATTTTATTGGTGTAGGCTGGAGCTGCTTC |
| yifN_KO_R | GTAACGTTGTGTTATTACTTTTTCAGAGTTTACTAAGGAGAGGTTTACTCATGGGAATTAGCCATGGTCC |
| fhuE_KO_F | CGTTGGGGAGACTAAGGCAGCCAGATGGCTGCCTTTTTTACAGGTGTTATGTGTAGGCTGGAGCTGCTTC |
| fhuE_KO_F | CACCCTCCTCCGGCATGAGCCTGACGACAACATAAACCAAGAGATTTCAAATGGGAATTAGCCATGGTCC |
| cysB_KO_F | TCACCCGCCAGGTGTGACGAAAAAACGATGTTCTGATGGCGTCTAAGTGGATGGTTTAACGTGTAGGCTGGAGCTGCTTC |
| cysB_KO_R | AAAAGAGAATATATTCCGGCACCTTCGCTACATAAAAGGTGCCGAAAATAACGCAAGAAAATGGGAATTAGCCATGGTCC |

Supplementary Table 1: List of primers used in this study.

| UniProt ID: | Protein | Description: | 1 | 2 | 3 | 4 |
| --- | --- | --- | --- | --- | --- | --- |
| **Hydrogen production and formate metabolism:** | | | | | | |
| P13024 | FdhE | Formate dehydrogenase formation protein | -1.05 |  |  |  |
| P07658 | FdhF | Formate dehydrogenase H | -1.31 |  | 4.56 | 6.48 |
| P24183 | FdnG | Formate dehydrogenase N subunit α |  | 1.92 |  | 3.54 |
| P0AAJ3 | FdnH | Formate dehydrogenase N subunit β |  | 1.74 |  |  |
| P32176 | FdoG | Formate dehydrogenase O subunit α |  | 2.09 | -1.92 | -1.40 |
| P0AAJ5 | FdoH | Formate dehydrogenase O subunit β |  |  |  | -1.70 |
| P19323 | FhlA | DNA-binding transcriptional activator |  | 1.01 | 3.34 | 3.92 |
| P69739 | HyaA | Hydrogenase 1 small subunit | -2.71 | 1.20 | -2.40 |  |
| P0ACD8 | HyaB | Hydrogenase 1 large subunit | -4.08 |  | -2.40 | 1.91 |
| P19931 | HyaE | Putative HyaA chaperone |  |  | -1.56 |  |
| P0AAJ8 | HybA | Hydrogenase 2 [Fe-S] protein |  |  | 4.06 | 3.85 |
| P0ACE0 | HybC | Hydrogenase 2 large subunit | -2.11 |  | 3.52 | 5.04 |
| P37182 | HybD | Hydrogenase 2 maturation protease |  |  | 3.79 | 4.77 |
| P69741 | HybO | Hydrogenase 2 small subunit |  |  | 3.85 |  |
| P0AEV4 | HycA | Regulator of the transcriptional regulator FhlA |  |  | 3.80 |  |
| P0AAK1 | HycB | Hydrogenase 3 [Fe-S] protein | -1.89 |  |  | 5.98 |
| P16431 | HycE | Hydrogenase 3 large subunit |  |  | 4.55 | 4.88 |
| P16432 | HycF | Hydrogenase 3 [Fe-S] protein |  |  | 6.09 |  |
| P16433 | HycG | Hydrogenase 3 [Fe-S] protein |  |  | 5.50 |  |
| P0AEV9 | HycI | Hydrogenase 3 maturation protease |  |  | 4.67 | 3.90 |
| P0AAK4 | HydN | Putative electron transport protein | -2.18 | 1.03 | 4.66 | 6.30 |
| P77668 | HyfI | Hydrogenase 4 catalytic subunit |  |  | 6.73 |  |
| P0A700 | HypA | Hydrogenase 3 Ni^2+^ incorporation protein |  |  |  | 3.01 |
| P0AAN3 | HypB | Hydrogenase isoenzymes Ni^2+^ incorporation protein |  |  | 3.46 | 3.93 |
| P24192 | HypD | Fe-(CN)_2_CO cofactor assembly scaffold protein |  |  | 3.04 | 3.51 |
| P24193 | HypE | Carbamoyl dehydratase |  |  | 3.78 | 3.69 |
| P30131 | HypF | Hydrogenase maturation protein |  |  | 3.20 | 3.95 |
| **Dissimilatory reductases in anaerobic respiration:** | | | | | | |
| P33937 | NapA | Periplasmic nitrate reductase subunit | 1.6 | 1.51 | 1.45 | 1.90 |
| P09152 | NarG | Nitrate reductase A subunit α |  |  | 4.35 | 3.98 |
| P11349 | NarH | Nitrate reductase A subunit β |  |  | 4.50 | 5.64 |
| P0AF28 | NarL | DNA-binding transcriptional dual regulator |  | 1.49 |  | 1.10 |
| P19318 | NarY | Nitrate reductase Z subunit β | 1.07 |  |  | -2.45 |
| P19319 | NarZ | Nitrate reductase Z subunit α | 1.27 |  |  |  |
| P08201 | NirB | Nitrite reductase (NADH) large subunit |  |  | 3.23 | 1.14 |
| P0A9I8 | NirD | Nitrite reductase (NADH) small subunit | -3.41 |  | 2.89 | 7.12 |
| P0A9C0 | GlpA | Anaerobic glycerol-3-phosphate dehydrogenase subunit A |  | 1.25 |  |  |
| P13035 | GlpD | Aerobic glycerol 3-phosphate dehydrogenase | 4.62 |  | -1.63 | -6.83 |
| P77374 | YnfE | Putative selenate reductase YnfE |  | 2.41 |  | 2.74 |
| P77783 | YnfF | Putative selenate reductase YnfF |  | 1.15 | 2.66 | 4.76 |
| P0AAJ1 | YnfG | Putative oxidoreductase YnfG |  | 1.82 |  |  |
| P18775 | DmsA | Dimethyl sulfoxide reductase subunit A |  |  | 4.24 | 3.69 |
| P69853 | DmsD | Redox enzyme maturation protein DmsD |  |  | 2.05 | 2.59 |
| **Quinone biosynthesis and NADH dehydrogenases:** | | | | | | |
| P00393 | Ndh | NADH:quinone oxidoreductase II | 1.71 | 1.23 | -4.95 | -5.79 |
| P0AFC7 | NuoB | NADH:quinone oxidoreductase subunit B |  |  |  | 1.01 |
| P33599 | NuoC | NADH:quinone oxidoreductase subunit CD |  |  |  | 1.69 |
| P0AFD1 | NuoE | NADH:quinone oxidoreductase subunit E |  | 1.64 | -1.00 | 1.53 |
| P31979 | NuoF | NADH:quinone oxidoreductase subunit F |  |  |  | 1.07 |
| P33602 | NuoG | NADH:quinone oxidoreductase subunit G |  |  |  | 1.83 |
| P0AFD6 | NuoI | NADH:quinone oxidoreductase subunit I |  | 1.50 |  | 1.74 |
| P0ABJ9 | CydA | Cytochrome bd-I subunit 1 | 3.72 | 1.86 |  | -4.56 |
| P0ABU0 | MenB | 1,4-dihydroxy-2-naphthoyl-CoA synthase |  | 1.33 | -1.01 |  |
| P29208 | MenC | O-succinylbenzoate synthase | -1.23 |  |  | 2.30 |
| P17109 | MenD | 2-succinyl-5-enolpyruvyl-6-hydroxy-3-cyclohexene-1-carboxylate synthase | -1.51 |  |  | 1.97 |
| P37353 | MenE | O-succinylbenzoate—CoA ligase |  |  | 2.04 |  |
| P38051 | MenF | Isochorismate synthase | -1.38 |  | -1.29 |  |
| P0A6A0 | UbiB | Ubiquinone biosynthesis protein |  | -1.81 |  |  |
| P26602 | UbiC | Chorismate lyase | -4.35 | -2.23 | -1.14 |  |
| P0AAB4 | UbiD | 3-octaprenyl-4-hydroxybenzoate decarboxylase | -1.38 |  |  |  |
| P64599 | UbiT | Anaerobic ubiquinone biosynthesis accessory factor | -1.04 |  |  | 2.66 |
| P45527 | UbiU | Ubiquinone biosynthesis protein |  |  |  | 2.58 |
| P45475 | UbiV | Ubiquinone biosynthesis protein UbiV |  |  |  | 1.24 |
| **Molybdenum cofactor biosynthesis and metal ion transport:** | | | | | | |
| P33590 | NikA | Ni(2+) ABC transporter periplasmic binding protein |  |  | 3.74 | 4.91 |
| P33594 | NikE | Ni(2+) ABC transporter ATP binding subunit NikE |  |  |  | 5.26 |
| P0AEZ9 | MoaB | Uncharacterized molybdopterin biosynthesis protein | 1.05 |  | 1.86 |  |
| P0A738 | MoaC | Cyclic pyranopterin monophosphate synthase |  |  |  | 1.74 |
| P30748 | MoaD | Molybdopterin synthase sulfur carrier subunit |  |  | 1.43 | 3.03 |
| P30749 | MoaE | Molybdopterin synthase catalytic subunit |  |  | 1.13 | 1.08 |
| P37329 | ModA | Molybdate ABC transporter periplasmic binding protein |  | 2.40 |  | 1.80 |
| P12281 | MoeA | Molybdopterin molybdotransferase | -1.40 |  | -1.11 |  |
| P78067 | YnjE | Rhodanese-like sulfurtransferase |  |  | 2.70 | 4.55 |
| **Glutamate and glutamine metabolism and nitrogen regulation:** | | | | | | |
| P0AE37 | AstA | Arginine N-succinyltransferase |  | -1.16 | 4.68 | 1.9 |
| P76216 | AstB | N-succinylarginine dihydrolase |  |  |  | 4.16 |
| P77581 | AstC | Succinylornithine transaminase |  |  | 2.03 | 5.50 |
| P76217 | AstD | Aldehyde dehydrogenase |  |  | 5.16 | 4.26 |
| P76215 | AstE | Succinylglutamate desuccinylase |  |  |  | 3.83 |
| P37902 | GltI | Glutamate/aspartate ABC transporter periplasmic binding protein | 1.58 |  | 5.05 | 3.49 |
| P0AAG3 | GltL | Glutamate/aspartate ABC transporter ATP binding subunit |  |  | 4.50 | 3.86 |
| P69908 | GadA | Glutamate decarboxylase A | -3.20 |  | -6.92 | -5.09 |
| P69910 | GadB | Glutamate decarboxylase B | -3.12 |  | -3.15 | -2.09 |
| P00370 | GdhA | Glutamate dehydrogenase | 2.02 | -1.34 | 4.17 |  |
| P0A9C5 | GlnA | Glutamine synthetase |  | 2.61 | -4.68 | -1.45 |
| P27249 | GlnD | Protein-PII uridylyltransferase/uridylyl-removing enzyme | 1.13 |  | 2.28 |  |
| P30870 | GlnE | Fused glutamine synthetase deadenylase/glutamine synthetase adenylyltransferase | 3.00 |  |  |  |
| P0AFB8 | GlnG | DNA-binding transcriptional dual regulator NtrC | -1.20 |  | 2.13 | 2.91 |
| P0AEQ3 | GlnH | L-glutamine ABC transporter periplasmic binding protein |  |  |  | 1.40 |
| P0AC55 | GlnK | Nitrogen regulatory protein PII-2 |  | 1.35 | 6.80 | 4.01 |
| P0AFB5 | GlnL | Protein histidine kinase NtrB |  |  | 1.73 | 2.34 |
| P10346 | GlnQ | L-glutamine ABC transporter ATP binding subunit |  |  | 1.04 | 1.57 |

Supplementary Table 2: Select differentially expressed proteins (DEPs) in *E. coli* MG1655 and AN62 across pressure conditions. Values represent log_2_ fold-changes in protein abundance comparing:

(1) MG1655 at 45 MPa vs. MG1655 at 0.1 MPa,

(2) AN62 at 45 MPa vs. AN62 at 0.1 MPa,

(3) AN62 at 0.1 MPa vs. MG1655 at 0.1 MPa, and

(4) AN62 at 45 MPa vs. MG1655 at 45 MPa.
